# Actin-driven cytoplasmic flows and microtubule transport organize metabolically distinct mitochondria during mouse oocyte maturation

**DOI:** 10.64898/2026.12.07.772124

**Authors:** Yash Rana, Daniel J. Needleman

## Abstract

Mitochondrial metabolism is spatially heterogeneous within mammalian oocytes, with high–membrane potential mitochondria surrounding the meiotic spindle. The mechanisms and consequences of this subcellular organization of mitochondrial metabolic state remain unclear. Here, we show that the metabolic patterning in mouse oocytes reflects intrinsic mitochondrial heterogeneity rather than direct regulation by spindle-associated biochemical signals. Mitochondria differ in protein composition and are reorganized during meiotic maturation through microtubule-associated transport and actin-driven cytoplasmic streaming. An advection–binding model, in which microtubule association varies with mitochondrial metabolic state, recapitulates metabolic patterning and responses to cytoskeletal perturbations. Finally, high–membrane potential mitochondria are preferentially partitioned into the second polar body, suggesting that cytoskeletal sorting may contribute to mitochondrial quality control by shaping the population inherited by the embryo. Together, these findings reveal how cytoskeletal dynamics organize metabolically distinct mitochondria and provide a quantitative framework for predicting mitochondrial self-organization during oocyte maturation.

## Introduction

Mitochondria are central to cellular homeostasis, regulating bioenergetics, anabolism, and signaling [1–3]. In mammals, mitochondrial inheritance is primarily maternal; paternal mitochondria are degraded upon fertilization [4, 5]. As a result, the mitochondria contained in the mature oocyte constitute the founder pool for all mitochondria in the organism.

The mature mammalian egg is generated through resumption of meiosis in prophase I–arrested oocytes stored in the ovary. Meiotic maturation proceeds with assembly of the meiosis I spindle, which migrates to the cell cortex to complete an asymmetric division before arresting again at metaphase II [6]. Throughout this process, mitochondria remain fragmented [7–9] and undergo dramatic spatial reorganization, clustering around the assembling meiosis I spindle before redistributing across the cytoplasm [10, 11]. Surprisingly, this reorganization is accompanied by the emergence of spatial domains of heterogeneous mitochondrial metabolic state [12–14]. Disruption of this spatial organization is associated with reduced developmental competence [10, 15, 16] and is a hallmark of reproductive aging [17, 18]. However, the mechanisms underlying the establishment of spatial metabolic patterning during mammalian meiotic maturation remain unclear.

During meiotic maturation in mouse oocytes, spindle-associated mitochondria at metaphase I and II exhibit higher membrane potential than those located distally [14]. Previous studies have investigated the mechanisms and functions of mitochondrial *distribution* during oocyte maturation [19–21]; however, the mechanisms and consequences of spatial patterning of mitochondrial *metabolic state* are less well characterized. In particular, it is unclear whether proximity to the meiotic spindle directly regulates mitochondrial metabolism or whether metabolic heterogeneity reflects intrinsic differences among mitochondria that are subsequently organized in space. Moreover, the functional consequences of this metabolic patterning during meiotic maturation remain unknown.

Here, we combine quantitative live imaging, micromanipulation, and biophysical modeling to investigate how spatial patterning of mitochondrial metabolism emerges in mouse oocytes. Our experiments suggest that spatial patterning of mitochondrial metabolism in mouse oocytes does not arise from local biochemical signaling by the meiotic spindle. Instead, we find that mitochondria are intrinsically heterogeneous in protein composition. This heterogeneity is spatially organized through a two-step cytoskeletal mechanism: bulk transport by actin-dependent cytoplasmic streaming, coupled with preferential association of high–membrane potential mitochondria with microtubules. A minimal biophysical model (Advection–Binding model) demonstrates that these two processes are sufficient to generate the observed metabolic gradients and responses to perturbation. Finally, we show that this spatial organization biases the metabolic state of mitochondria segregated between the polar body and the oocyte proper during meiosis II, suggesting that spindle-associated spatial patterning shapes the mitochondrial pool transmitted to the embryo and may contribute to mitochondrial quality control prior to fertilization.

### Metaphase II spindle-associated mitochondria exhibit differential metabolic states

To investigate whether mitochondrial metabolism exhibits subcellular heterogeneity in metaphase II–arrested mouse oocytes, we performed spatially resolved quantitative measurements of mitochondrial metabolic state using two complementary approaches. First, we assessed the mitochondrial inner membrane potential (Φ), a key determinant of mitochondrial function, including ATP production, calcium buffering, and quality control [22– 24]. We stained oocytes with tetramethylrhodamine methyl ester (TMRM), a cationic dye that is sequestered in the mitochondrial matrix, and whose concentration increases with increasing mitochondrial membrane potential [14, 25, 26]. To control for spatial variation in mitochondrial abundance, we normalized TMRM intensity to a potential-insensitive mitochondrial marker (MitoTracker Green or mitochondria-targeted GFP) (Methods) (Fig. 1a). Consistent with previous observations in mouse oocytes [14], the mitochondrial-abundance–normalized TMRM signal decreased with distance from the metaphase II spindle (Fig. 1b). These measurements demonstrate that there is a spatial gradient in mitochondrial membrane potential relative to the meiotic spindle.

**Figure 1:**
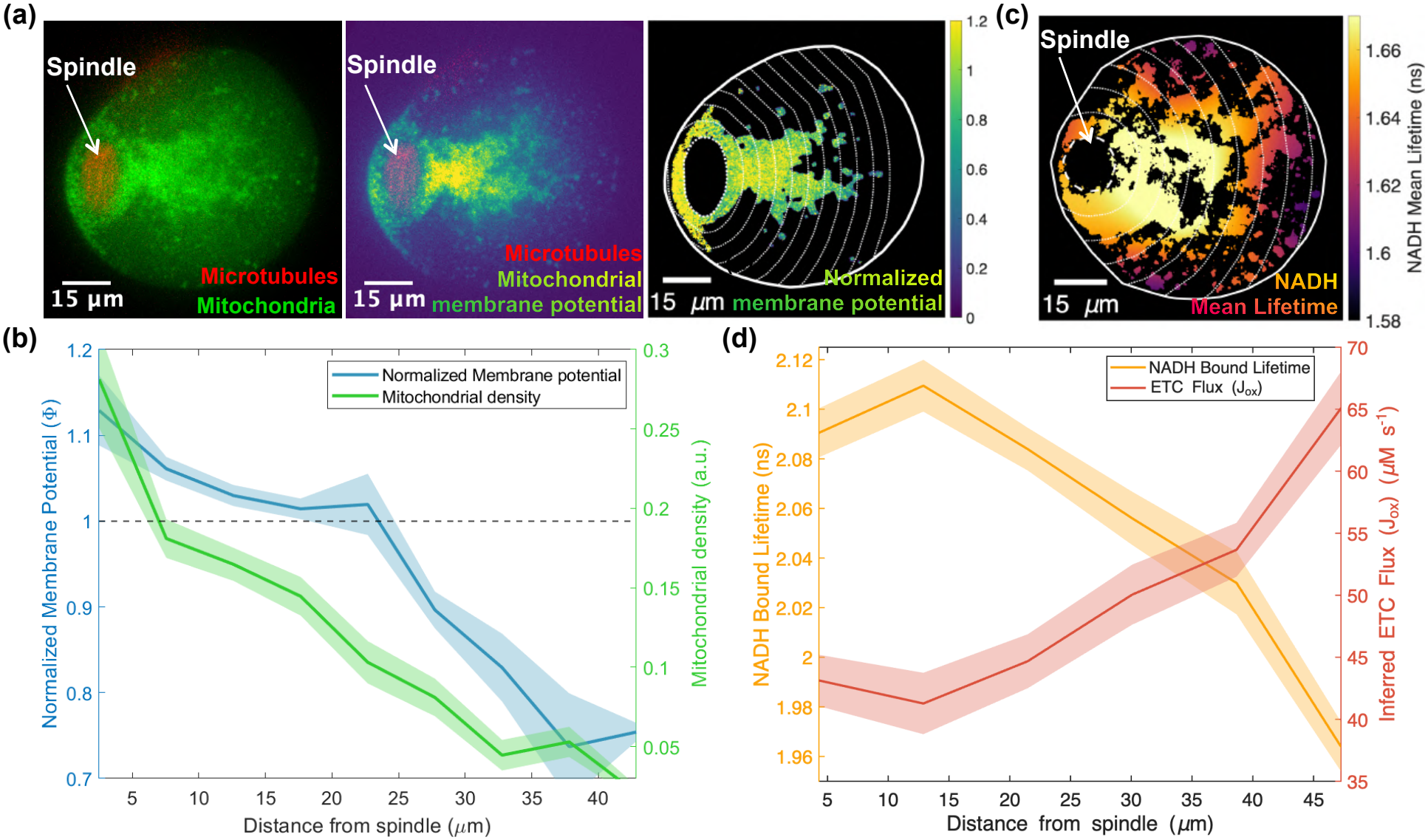
Spatial patterning of mitochondrial metabolic activity in metaphase II–arrested mouse oocytes. (a)Representative images of metaphase II–arrested mouse oocytes showing (left) mitochondria (mitochondria-targeted EGFP) and microtubules (SiR-tubulin), (center) mitochondrial membrane potential measured by TMRM, and (right) normalized membrane potential (TMRM signal normalized to mitochondrial EGFP) (b) Quantification of normalized mitochondrial membrane potential (blue) (TMRM signal normalized to mitochondrial EGFP, Methods) and mitochondrial density (green) as a function of distance from the spindle, using concentric ring segmentation shown in (a) (mean ± s.e.m.) (*n* = 12) (c) Heatmap of mean NADH fluorescence lifetime measured by fluorescence lifetime imaging microscopy (FLIM) in metaphase II–arrested mouse oocytes. (d) Quantification of NADH bound lifetime (yellow) and inferred electron transport chain (ETC) flux, *J* _ox_ (red), as a function of distance from the spindle. *J* _ox_ was inferred from FLIM measurements using a coarse-grained NADH redox model [33] (mean ± s.e.m.; *n*= 22).

As an alternative, and complementary method for assessing spatial variation in mitochondrial metabolic state, we performed fluorescence-lifetime imaging microscopy (FLIM) of endogenous NADH in metaphase II–arrested oocytes. NADH is an autofluorescent coenzyme that donates electrons to the electron transport chain (ETC) [27]. The fluorescence lifetime of NADH depends on its molecular environment and enzyme-binding state [28], so NADH FLIM has been widely used to probe cellular metabolic state [29–32]. Yang et al. developed a coarse-grained NADH redox model that uses NADH fluorescence lifetime measurements to infer ETC flux, *J* _ox_, at subcellular resolution in metaphase II–arrested mouse oocytes [33]. Briefly, photon-arrival histograms are fit to a biexponential decay to extract the fraction of enzyme-bound NADH and the fluorescence lifetimes of free,*τ* _free_, and enzyme-bound,*τ* _bound_, NADH. These parameters are incorporated into a redox model based on reversible Michaelis–Menten kinetics and calibrated against oxygen-consumption measurements to infer *J* _ox_. Using this approach, Yang et al. identified radial variation in inferred ETC flux across the mouse oocyte. To test variation relative to the meiotic spindle, we quantified mitochondrial NADH lifetime parameters in concentric regions surrounding the spindle (Fig. 1c). We observed that NADH-bound lifetime was longer near the spindle, and the enzyme-bound fraction and NADH fluorescence intensity were higher in more distal regions. (Fig. 1d, Supplementary Fig. S1). Applying the calibrated redox model [33] to our FLIM measurements, we found that inferred ETC flux was lower in mitochondria near the spindle than in the more distant regions (Methods, Fig. 1d). These results further indicate that mitochondrial metabolic state varies with distance from the meiotic spindle.

Taken together, these complementary measurements suggest that mitochondrial metabolic state in metaphase II oocytes is spatially patterned relative to the meiotic spindle. We next investigated the mechanisms underlying the emergence and maintenance of this spatial pattern.

### Mitochondrial metabolic patterning is robust to perturbations of the spindle and associated structures

We considered two general classes of mechanisms as possible explanations of the spatial patterning of mitochondrial metabolism relative to the metaphase II spindle: **(1)** mitochondria are intrinsically homogeneous but spindle-proximal signals locally modulate their metabolic activity, or **(2)** mitochondria are intrinsically heterogeneous and are spatially sorted by transport processes that depend on their metabolic state.

To test the role of spindle-proximal signals in maintaining the spatial patterning of mitochondrial metabolic activity, we systematically perturbed factors which we hypothesized might produce such signals and quantified the effect on mitochondrial metabolic patterning. As microtubules are the main structural components of the meiotic spindle, we first disrupted microtubules. Treatment of metaphase II arrested oocytes with nocodazole (exposure to 10 *µ*M nocodazole for 1 hour) resulted in the loss of visible spindle microtubules and caused chromosomes to collapse into a cluster at the cortex. Despite the large reduction in microtubules, the spatial gradient of mitochondrial membrane potential persisted around the DNA mass (Fig. 2a,b). In mouse oocytes, the metaphase II spindle is located at the cellular cortex adjacent to an actin-rich cap [6, 34]. To test the contribution of the actin cap to maintaining the metabolic gradient, we next perturbed the actin cytoskeleton. Treatment of metaphase II arrested oocytes with latrunculin A (exposure of 10 *µ*M latrunculin for 1 hour) eliminated the cortical actin cap and caused local clustering of mitochondria; however, the spatial gradient of mitochondrial membrane potential did not substantially change (Fig. 2a,c).

**Figure 2.**
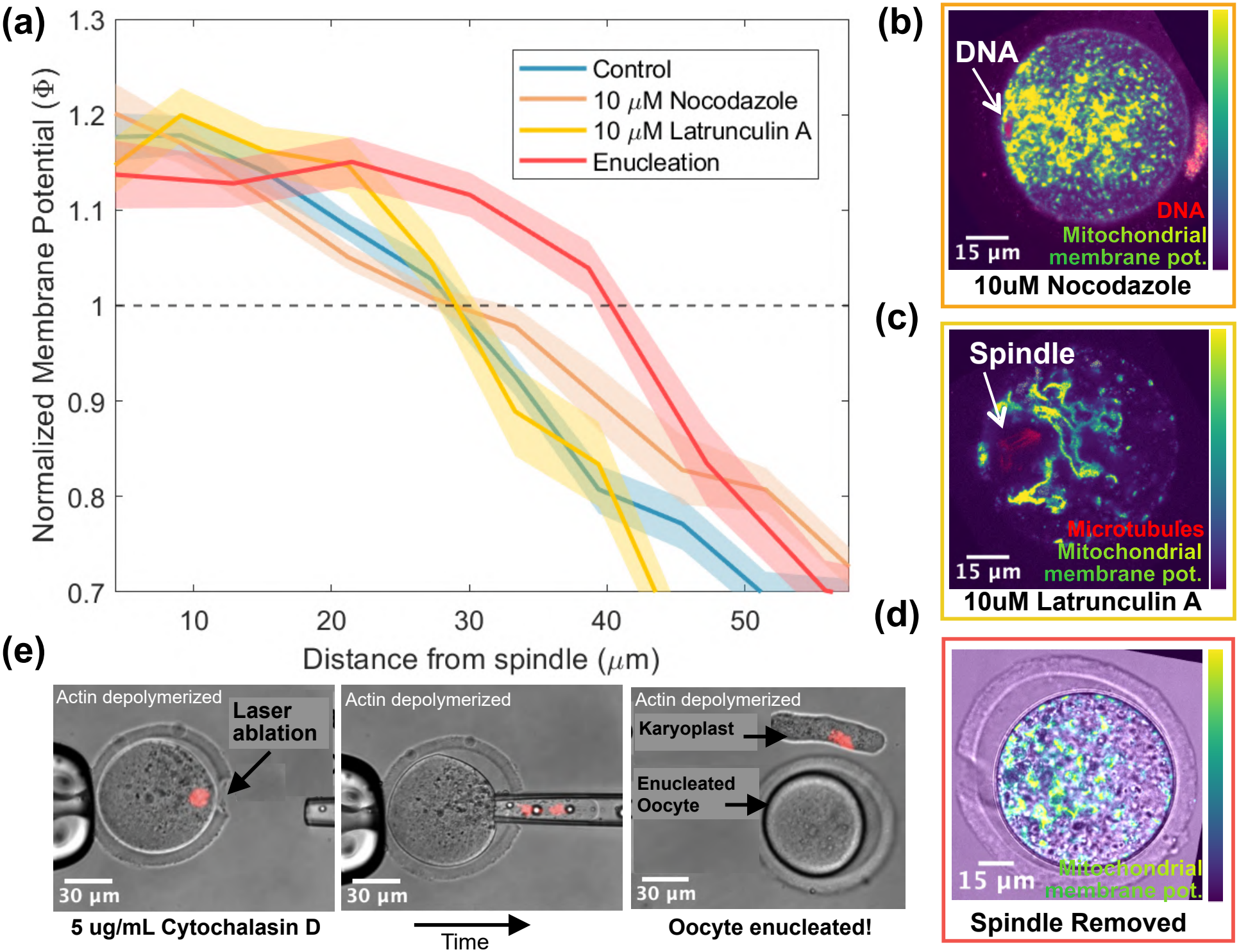
Microtubules, actin, and chromosomes are not required to *maintain* the mitochondrial metabolic gradient. (a) Quantification of normalized mitochondrial membrane potential as a function of distance from the original position of the spindle following perturbations of microtubules, actin, or enucleation (i.e. spindle removal) (mean ± s.e.m.) (b) Representative image of oocytes with disrupted microtubule network following 10 µM Nocodazole treatment (*n*= 24) (c) Representative image of oocytes with disrupted actin network following 10 µM Latrunculin A treatment (*n*= 32) (d) Representative image of an enucleated oocyte following mechanical removal of the metaphase II spindle (*n*= 21). (e) Micromanipulation strategy for spindle removal: Actin depolymerization (5 *µ*g/mL cytochalasin D) frees the spindle, which is extracted using a biopsy needle and micromanipulator.

Because perturbing microtubules or actin leaves behind other spindle-associated components, including chromosomes, we next tested the impact of removing the entire metaphase II spindle, including the chromosomes, via micromanipulation [35]. Remarkably, the gradient of mitochondrial metabolic activity, measured relative to the former spindle position, was still present even 1 hour after this enucleation (Fig. 2 d,e). Together, these perturbations indicate that neither the microtubule scaffold, the actin cortex, the chromosomes, nor any other spindle-associated structure is required to *maintain* the spatial patterning of mitochondrial metabolism.

### Spatial patterning of mitochondrial metabolism requires mitochondrial transport

Since removing the spindle does not alter the spatial pattern of mitochondrial activity in metaphase II–arrested mouse oocytes (Fig. 2 a,d), we conclude that the presence of the spindle is not necessary to *maintain* this spatial pattern. However, since the spatial pattern of mitochondrial activity is normally structured relative to the spindle, we hypothesized that the spindle might nonetheless be able to influence mitochondrial organization. Thus, we next sought to test how displacing the spindle inside the oocyte impacts the spatial pattern of mitochondrial activity.

Using micromanipulation, we performed intracytoplasmic spindle transfer [36] to reposition the spindle within metaphase II–arrested mouse oocytes. Briefly, we depolymerized the actin cytoskeleton with cytochalasin D (5 *µ*g/mL) and used a micropipette to gently displace the spindle to the opposite pole of the oocyte, transferring as little cytoplasm as possible (Fig. 3 a,b). We then quantified the spatial gradient of mitochondrial metabolism following spindle relocation while maintaining cytochalasin D in the culture medium. We observed that the spatial gradient of mitochondrial membrane potential remained unchanged with respect to the cell but now appeared “inverted” relative to the new spindle position (Fig. 3 c,e). This inverted metabolic gradient could persist for up to 3 hours post-spindle transfer if oocytes remained in the presence of cytochalasin D (Supplementary Fig. S2, Supplementary Video 1▸). These results indicate that in the absence of an intact actin cytoskeleton, the spatial patterning of mitochondrial metabolism is unresponsive to changes in the position of the spindle.

**Figure 3.**
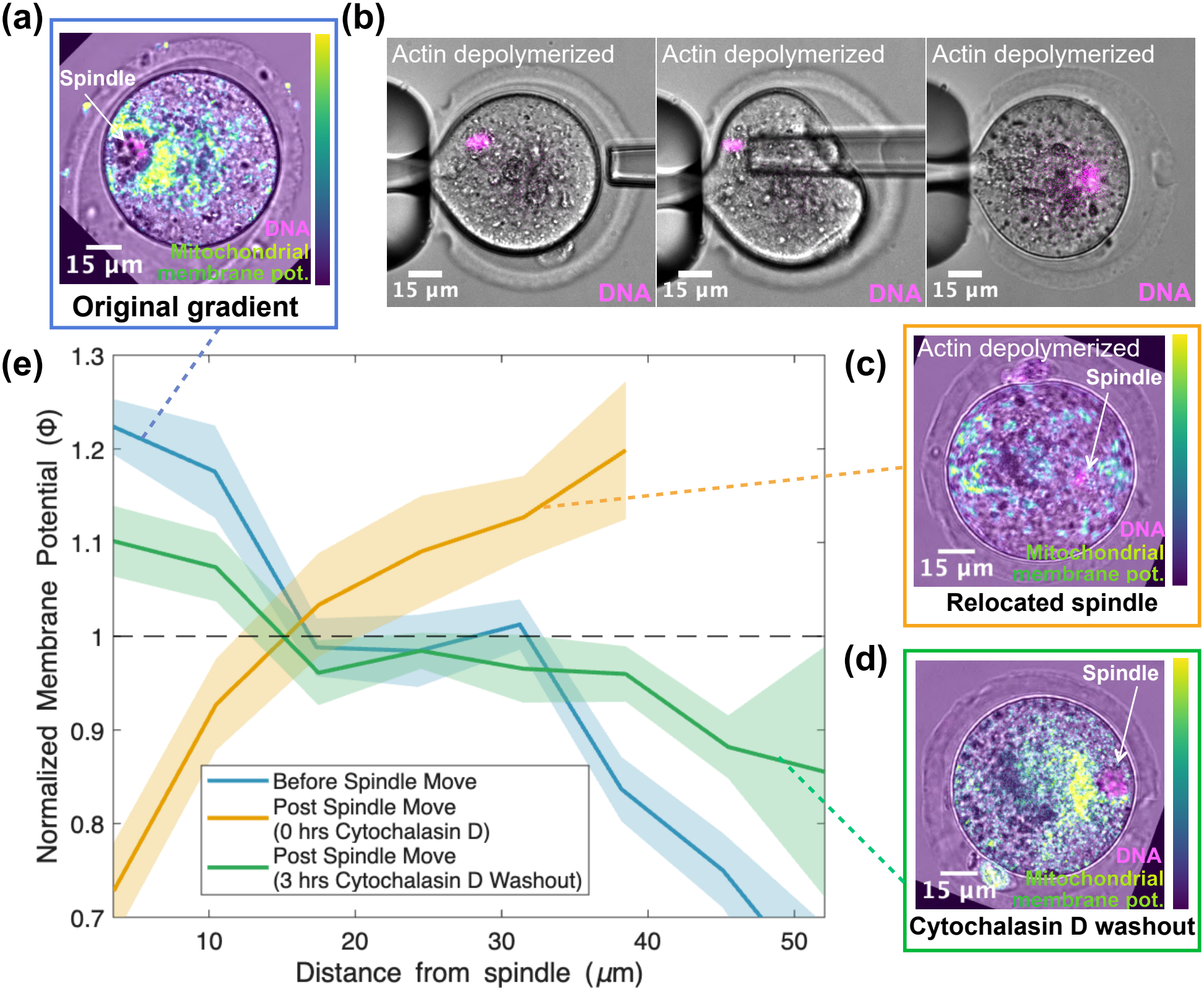
Spindle repositioning induces actin-dependent mitochondrial reorganization and re-establishment of mitochondrial metabolic gradient. (a) Representative metaphase II–arrested oocyte showing the original spatial gradient of mitochondrial membrane potential, with high–membrane potential mitochondria enriched near the spindle. (b) Micromanipulation strategy for spindle repositioning. Under actin-depolymerized conditions (cytochalasin D, 5*µ*g/mL), the spindle is displaced to the opposite pole using a biopsy pipette and micromanipulator. (c) Representative oocyte following spindle relocation in the presence of cytochalasin D. (d) Representative oocyte 3 hrs following washout of cytochalasin D. (e) Quantification of normalized mitochondrial membrane potential as a function of distance from the spindle under control conditions (blue), after spindle relocation in the presence of cytochalasin D (orange), and 3 hrs following washout of cytochalasin D (green) (mean±s.e.m.) (*n*= 13)

We next investigated how allowing the actin cytoskeleton to reform after spindle displacement impacts the spatial patterning of mitochondrial metabolism. Upon removal of cytochalasin D, mitochondria became motile and, within 3 hours, re-localized around the new spindle position (Fig. 3 d). The increased movement of mitochondria in the presence of actin is expected, as previous studies have demonstrated that actin drives mitochondrial transport in mouse oocytes [11, 21, 36]. After the mitochondria re-localized, the spatial pattern of mitochondrial membrane potential was completely re-established, centering around the new spindle position (Fig. 3 e, Supplementary Video 2▸). These results demonstrate that actin-driven transport can both re-localize mitochondria around the meiotic spindle and re-establish the spatial pattern of mitochondrial metabolic activity.

Together, these experiments suggest that spindle proximity does not directly regulate mitochondrial metabolic state. Instead, the spindle’s position impacts actin-dependent mitochondrial transport, and mitochondrial transport is required to establish the spatial patterning of mitochondrial metabolic activity around the spindle.

### Metaphase II spindle-associated mitochondria exhibit differential protein composition

The persistence of the metabolic gradient, even when mitochondria were physically decoupled from the spindle, suggests that the mitochondrial metabolic gradient may reflect intrinsic heterogeneity within the mitochondrial population. Previous work indicates that mitochondria can exhibit genetic and non-genetic heterogeneity within a single cell [37–39]. Recent studies in human oocytes reported reduced abundance of D-LAT, a component of the pyruvate dehydrogenase complex, in mitochondria proximal to the nucleus at the germinal vesicle stage [40]. To test whether mitochondria in metaphase II–arrested mouse oocytes exhibit spatial differences in metabolic enzyme abundance, we analyzed the distribution of key mitochondrial proteins by immunofluorescence. To control for spatial variation in mitochondrial content, we normalized the fluorescence signal of each protein of interest to antibody staining of mitochondria-targeted GFP, yielding a measure of relative protein abundance per unit mitochondrial mass across the oocyte (Fig. 4 a).

**Figure 4.**
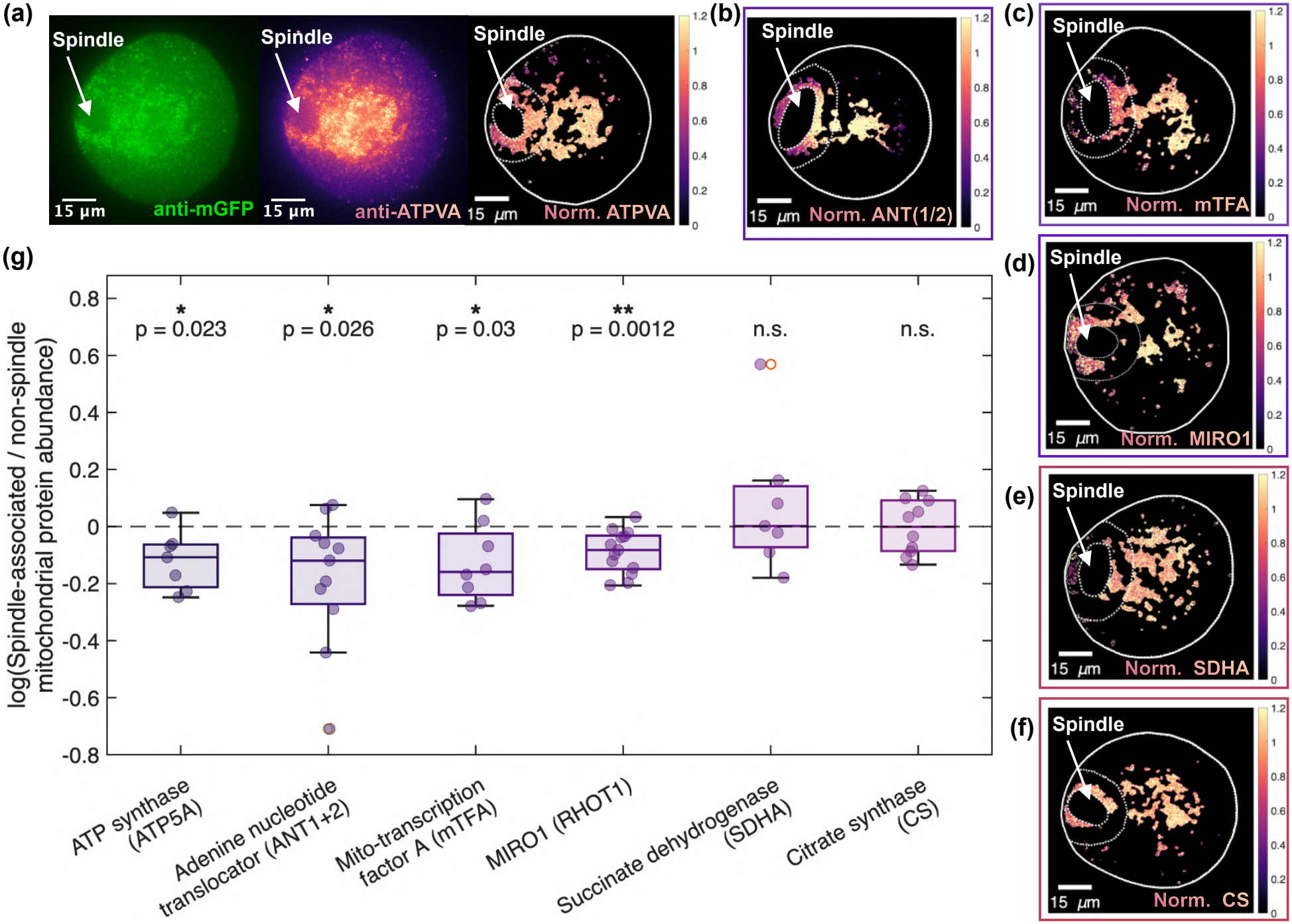
Spindle-associated subcellular variation in mitochondrial protein composition. (a) Immunofluorescence strategy for quantifying mitochondrial protein composition. Oocytes expressing mitochondria-targeted EGFP were stained with antibodies against GFP to report mitochondrial mass and against proteins of interest. Protein immunofluorescence was normalized to anti-GFP signal to estimate protein abundance per unit mitochondrial mass. Representative images show anti-mGFP (left), anti-ATP5A (center), and GFP-normalized ATP5A immunofluorescence (right). (b–f) Representative heatmaps of normalized mitochondrial protein abundance for (b) adenine nucleotide translocator 1/2 (ANT1/2), (c) mitochondrial transcription factor A (mTFA), (d) MIRO1 (RHOT1), (e) succinate dehydrogenase subunit A (SDHA), and (f) citrate synthase (CS). White outlines indicate the oocyte boundary and spindle-associated region. (g) Natural logarithm ratio of spindle-associated to non-spindle-associated normalized protein abundance for ATP5A (*n*= 7), ANT1/2 (*n*= 11), mTFA (*n*= 8), MIRO1 (*n*= 13), SDHA (*n*= 7), and CS (*n*= 10). Individual points represent oocytes; boxes show the median and interquartile range. The dashed line at zero indicates equal relative abundance. Two-sided one-sample *t*-tests compared each protein’s per-oocyte log ratios with zero. ^*\**^*P<*0.05, ^*\*\**^*P<*0.01; n.s., *P*≥0.05.

We observed that spindle-associated mitochondria exhibited significantly lower normalized abundance of ATP synthase subunit *α* (ATP5A,*P*= 0.023), adenine nucleotide translocator 1/2 (ANT1/2,*P* = 0.026), mitochondrial transcription factor A (mTFA,*P* = 0.030), and MIRO1 (RHOT1, *P*= 0.0012) relative to non-spindle-associated mitochondria (Fig. 4b–d,g). In contrast, succinate dehydrogenase subunit A (SDHA) and citrate synthase (CS) showed no significant difference between these regions (Fig. 4e–g). Our data suggest that mitochondria in metaphase II oocytes exhibit intrinsic proteomic heterogeneity whose spatial organization correlates with the observed metabolic activity gradient. Together with our finding that mitochondrial membrane potential can be decoupled from spindle position, these results suggest that the observed mitochondrial metabolic gradient is associated with intrinsic mitochondrial heterogeneities rather than a result of direct local regulation by the spindle.

### Two cytoskeletal processes drive spatial sorting of metabolically distinct mitochondria

Our immunofluorescence experiments suggest that the metabolic gradient reflects intrinsically heterogeneous mitochondria, while our spindle relocation experiments demonstrate that mitochondrial transport is required to re-establish this gradient at the metaphase II spindle. To understand how metabolically distinct mitochondria migrate to establish this spatial patterning, we tracked mitochondrial density and membrane potential throughout meiotic maturation (Supplementary Fig. S3, Supplementary Video 3▸). We observed two distinct phases of global mitochondrial transport: (1) during the formation of the metaphase I spindle following germinal vesicle breakdown, and (2) during the transition to metaphase II arrest following anaphase I.

Following release from prophase I arrest, meiotic maturation initiates with the nucleation of acentriolar microtubule-organizing centers (MTOCs), which migrate toward the cell center to assemble the metaphase I spindle [41]. During this phase, we observed mitochondria associating with inwardly migrating MTOCs and progressively accumulating at the assembling metaphase I spindle (Fig. 5 a, b, Supplementary Video 4▸). This is consistent with the previously reported dynein-dependent association of mitochondria with MTOCs in mammalian oocytes [10, 19, 42]. Notably, as mitochondria accumulated at the assembling spindle, we observed a progressive increase in the normalized membrane potential of spindle-associated mitochondria relative to the cytoplasmic population (Fig. 5 b). We hypothesize that mitochondria with higher membrane potential preferentially associate with microtubules, contributing to their enrichment at the metaphase I spindle.

**Figure 5:**
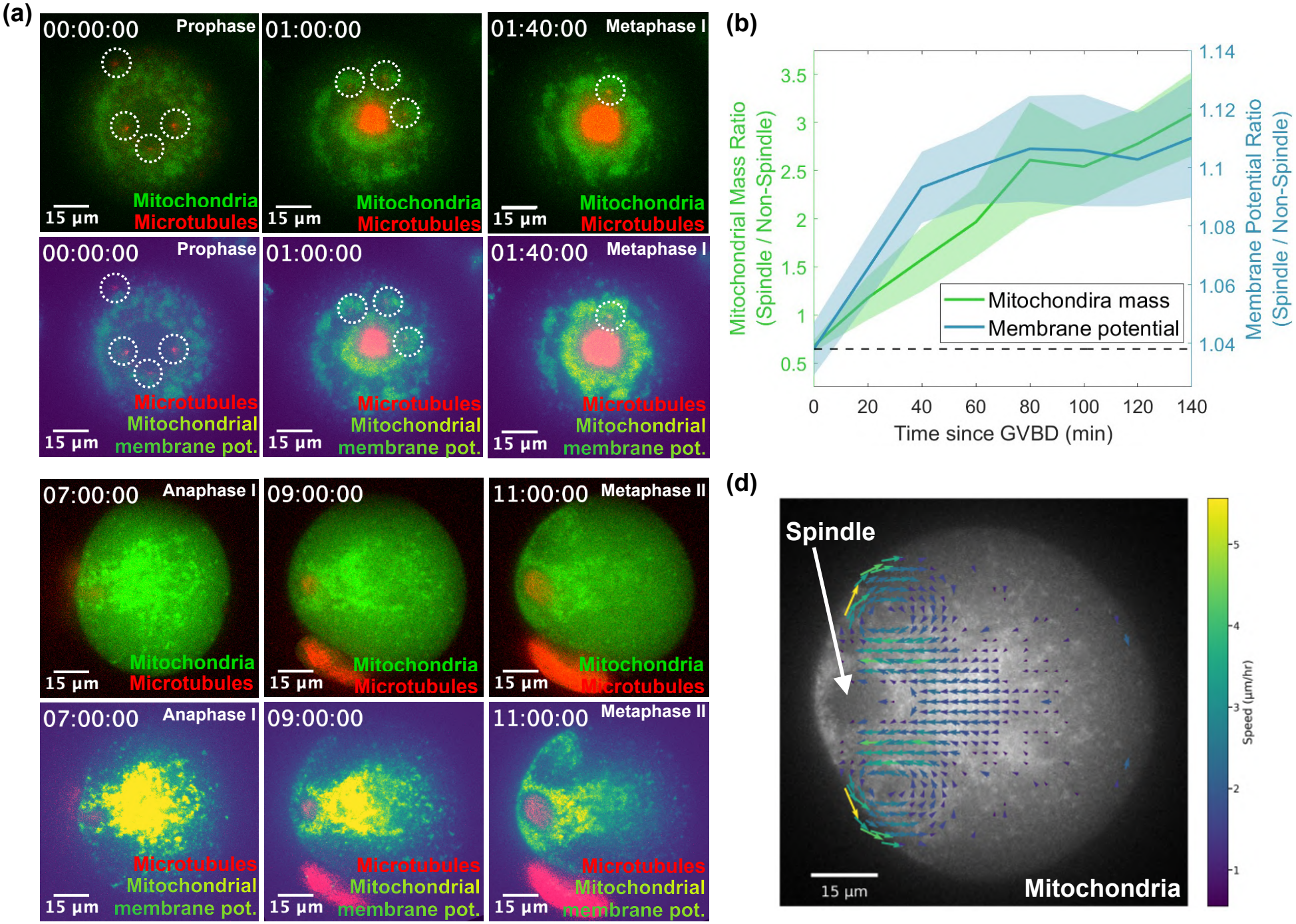
Preferential microtubule association and actin-driven cytoplasmic flows pattern mitochondrial distribution and metabolism during meiotic maturation. (a) Representative time-lapse images showing mitochondrial distribution (mEGFP, green) and microtubules (MAP4–RFP, red) and corresponding mitochondrial membrane potential (TMRM) during germinal vesicle breakdown (GVBD) and assembly of the metaphase I spindle (b) Quantification of mitochondrial mass (green) and normalized membrane potential (blue) in spindle-associated versus cytoplasmic regions over time following GVBD (mean ± s.e.m.) (*n*= 25) (c) Representative time-lapse images showing mitochondrial distribution (mEGFP, green) and microtubules (SiR-tubulin, red) and corresponding mitochondrial membrane potential (TMRM) following anaphase I and during metaphase II spindle formation. (d) Mean particle image velocimetry (PIV) velocity field of mitochondrial motion in metaphase II–arrested oocytes (*n*= 3).

Following metaphase I spindle assembly, the spindle migrates to the cortex to undergo anaphase I (Supplementary Fig S3), consistent with previous observations [20, 43]. At the completion of anaphase I, mitochondria are excluded from the polar body and retained near the center of the oocyte (Fig. 5 c; [19, 20]). During this stage, high-potential mitochondria concentrated near the cell center and dissociated from the cortical spindle (Fig. 5 c). As the oocyte entered metaphase II arrest, we observed a second phase of mitochondrial redistribution (Fig. 5 c). To characterize this transport, we performed particle image velocimetry (PIV) analysis following anaphase I. Mitochondrial velocity fields exhibited vortical flows directed toward the cortical metaphase II spindle (Fig. 5 d, Supplementary Video 5▸). The magnitude and spatial pattern of these flow fields closely resembled previously described Arp2/3-dependent cytoplasmic streaming in mouse oocytes [21, 34]. As mitochondria migrated, the characteristic spatial gradient of mitochondrial density and normalized membrane potential emerged around the metaphase II spindle (Fig. 1 b, Supplementary S3). These observations suggest that actin-driven cytoplasmic flows transport mitochondria toward the cortex, contributing to establish the spatial gradient of mitochondrial density and normalized membrane potential observed in metaphase II-arrested oocytes.

Together, these results suggest that the spatial sorting of metabolically distinct mitochondria is driven by two cytoskeletal processes: (1) preferential association of high membrane potential mitochondria with microtubules, (2) actin-driven cytoplasmic flows that reposition mitochondria toward the cortical metaphase II spindle.

### Advection-Binding Model explains spatial sorting of mitochondrial sub-populations

Our experiments suggest that metabolic heterogeneity is intrinsic to mitochondria, and that their spatial patterning arises from two processes: cytoplasmic flow-driven transport and preferential association of high–membrane-potential mitochondria with microtubules. To test whether these processes are sufficient to generate the observed metabolic gradient, we constructed a minimal biophysical model (Advection-Binding Model). We model mitochondrial membrane potential,*ϕ* _*α*_, as an intrinsic property that varies across the mitochondrial population. Microtubule–mitochondria interactions, mediated in cells by adaptor proteins and motor complexes [44, 45], are modeled as a reversible binding process with rates *k*_*on*_ and *k*_*off*_. Motivated by our experimental observations, we postulate that the binding strength 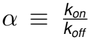 increases with membrane potential (for simplicity, we assume *α* ∝ *ϕ* ≡ *ϕ* _*α*_). Microtubule-bound mitochondria are treated as immobile, whereas unbound mitochondria undergo transport consisting of (i) random undirected motion, modeled as an effective diffusion with diffusion constant *D*_0_, and (ii) directed motion driven by cytoplasmic streaming with spatio-temporally varying velocity **v**(**x**,*t*) (Fig. 6 a). Assuming binding and unbinding kinetics are fast compared to spatial transport, we coarse-grain the system to obtain an effective transport equation for mitochondrial density, *c*_*α*_(**x**,*t*), with a membrane potential dependent binding strength *α*(*ϕ* _*α*_) and a specified background microtubule field *ρ*(**x**), (Eq. (1); Supplementary Information).

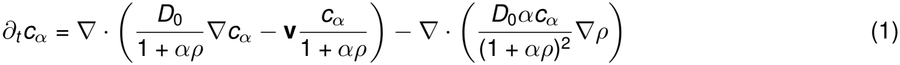

**Figure 6:**
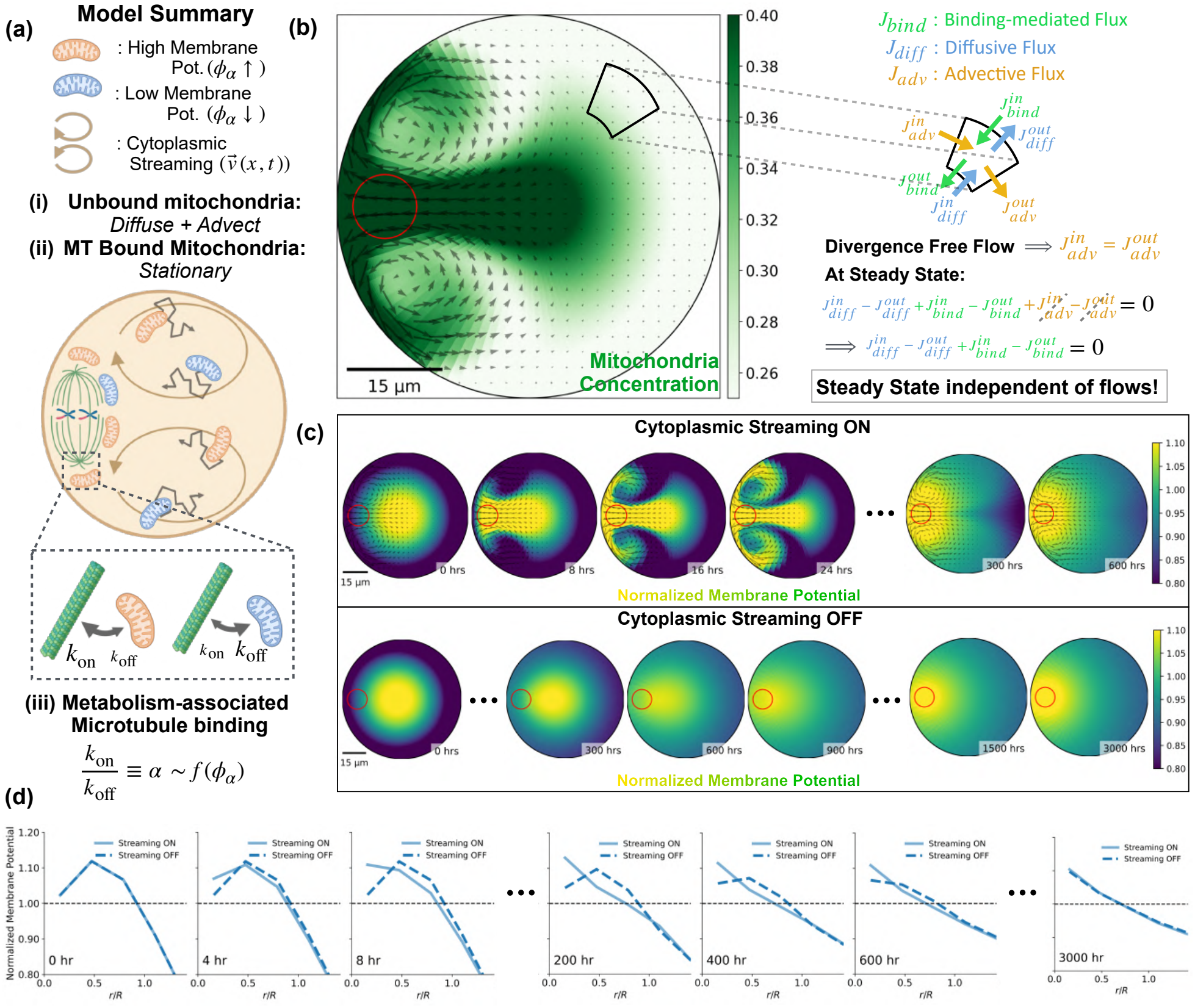
Advection-Binding Model for Mitochondrial Self-Organization. (a) Schematic of the advection–binding model: (i) Unbound mitochondria undergo diffusion and advection by cytoplasmic streaming, whereas (ii) microtubule-bound mitochondria are stationary. (iii) Microtubule association is modeled as a reversible binding process whose strength increases with mitochondrial membrane potential. (b) Representative snapshot of simulated mitochondrial concentration (green) and velocity field. Microtubule density is modeled as a constant over (red circle) followed by exponential decay in space. (c) Temporal evolution of normalized mitochondrial membrane potential in simulations with cytoplasmic streaming ON (top) and OFF (bottom). (d) One-dimensional profiles of normalized membrane potential over time for simulations with streaming ON and OFF.

The resulting dynamics are governed by two sets of fluxes: (1) advection–diffusion fluxes, 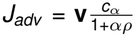 and 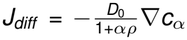, that redistributes unbound mitochondria, and (2) a binding-mediated flux,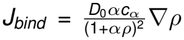 that arises from spatial variation in microtubule density, whereby increased local binding probability drives a net flux of mitochondria toward these regions. The competition between redistribution and binding leads to an accumulation of mitochondria in microtubule-dense regions. Because binding strength increases with membrane potential, high–membrane–potential mitochondria are preferentially retained in microtubule-dense regions, thereby establishing a spatial gradient in mitochondrial metabolic activity (Supplementary Information). Surprisingly, the model predicts that the steady-state spatial distribution of mitochondria is independent of cytoplasmic flows. Intuitively, cytoplasmic flows continuously move mitochondria around the cell but cannot cause them to accumulate at any specific location because the flow field is divergence-free due to incompressibility [46] (Fig. 6 b). Thus, in this model, the steady-state gradient is determined solely by the location and the strength of mitochondria-microtubule binding interactions. However, flows still control the kinetics of pattern formation. A simple scaling argument shows that the relaxation time scales as 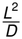in the diffusive regime and accelerates to 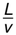 when advection dominates. (*vL*≫*D*)

To further investigate this model, we numerically simulated the temporal evolution of the total mitochondrial concentration, *C*= ∫_*α*_ *c*_*α*_, and normalized membrane potential,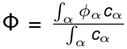, using a finite-volume scheme on a polar grid (Methods). The initial mitochondrial distribution was chosen to be a central plateau with an exponential decay. Microtubule density was modeled as a static, off-center plateau (red circle, fig 6 b), with an exponential decay. Cytoplasmic flows were imposed using experimentally motivated velocity fields ([34], [47]), and Péclet number 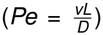. Simulations showed that mitochondria follow cytoplasmic flow fields and accumulate in the microtubule-dense region, with preferential enrichment of high–membrane–potential mitochondria (Fig. 6 c,d). Consistent with theoretical predictions, the final steady-state distribution was identical with and without cytoplasmic flows (Fig. 6 c,d, Supplementary Video 6▸). Instead, cytoplasmic flows enhanced spatial mixing of unbound mitochondria, thereby reducing the time required to encounter microtubule-rich regions and accelerating convergence to steady state (Fig. 6 c,d, Supplementary Video 6▸). Together, these simulations show that cytoplasmic flow–driven transport and membrane potential–associated microtubule binding are sufficient to generate spatial gradients of mitochondrial metabolic state.

### Advection–binding model predicts that microtubules are required to establish spatial patterning of mitochondrial metabolism

To test whether the minimal set of ingredients identified in our model is sufficient to reproduce experimental measurements of mitochondrial density and normalized membrane potential in metaphase II–arrested mouse oocytes, we simulated the transition from anaphase I to metaphase II arrest. We initialized the simulation with a mitochondrial distribution mimicking the end of anaphase I, and approximated the spindle microtubule density as a static, off-center plateau (red circle, fig 7 a) positioned near the cortex. We used an effective mitochondrial diffusion coefficient of *D*_0_ = 0.36*µ*m ^2^ h^*−*1^ and set the peak cortical slip speed to *U* _max_ = 1.87 nm s^*−*1^ (6.73*µ*m h ^*−*1^), using the value reported by Liao and Lauga [47] for the slip speed. Under these conditions, the model generated spatial profiles of mitochondrial density and normalized membrane potential that closely mirrored our experimental observations (Fig. 7 a,b, Supplementary Video 7▸). In the simulation, cytoplasmic flows advected mitochondrial mass toward the spindle region, while membrane potential–associated microtubule interaction selectively retained mitochondria with high potential. These results suggest that the minimal physical ingredients in our model: (1) advective mitochondrial transport and (2) membrane potential–associated microtubule interaction, are sufficient to generate the metabolic gradient observed in vivo.

**Figure 7:**
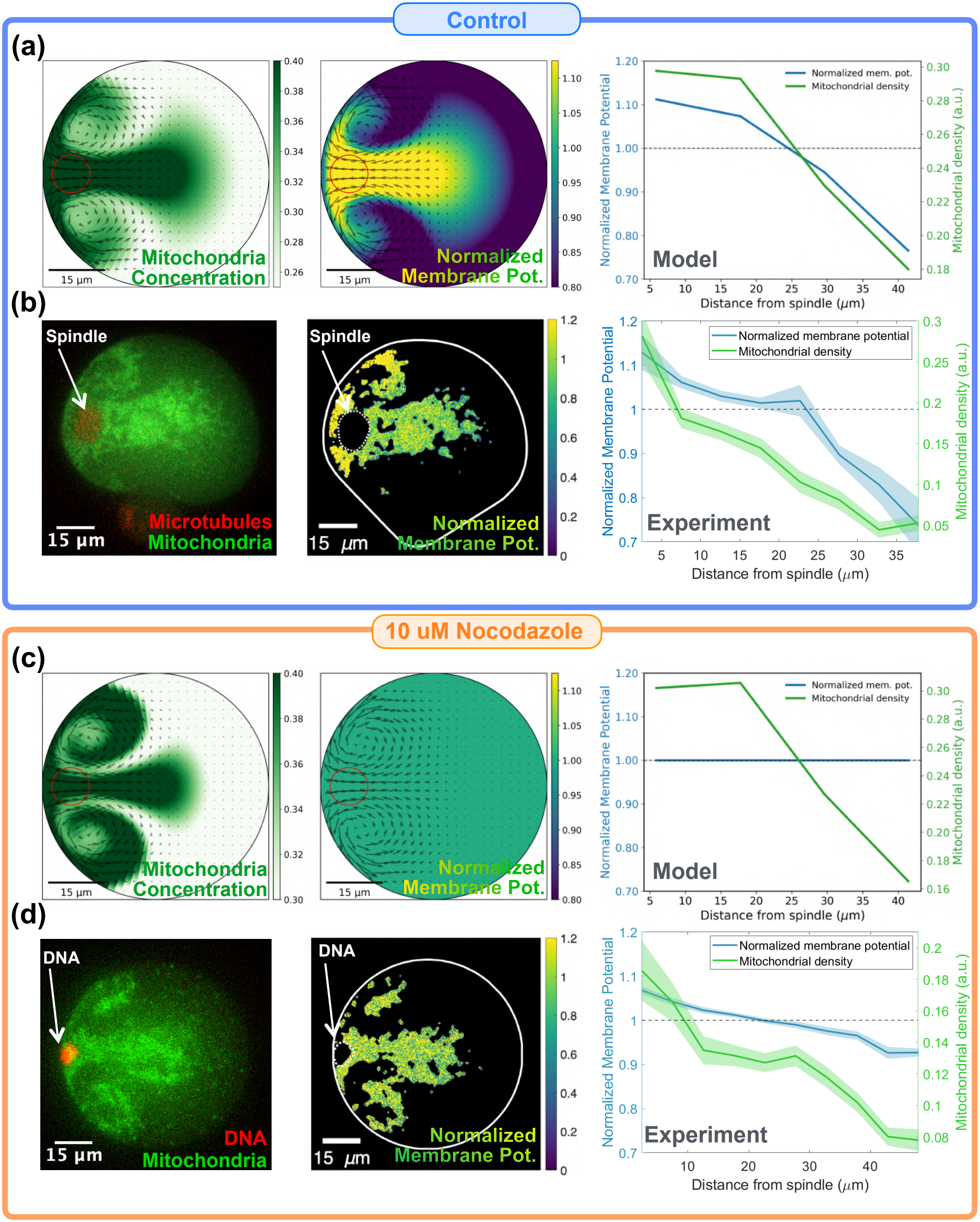
Advection–binding model recapitulates mitochondrial metabolic patterning and its loss upon microtubule perturbation. (a) Model predictions under control conditions showing mitochondrial concentration (left), normalized membrane potential (center), and corresponding radial profiles of mitochondrial density and normalized membrane potential (right). (b) Experimental measurements under control conditions showing mitochondria and microtubules (left), normalized membrane potential (center), and corresponding radial profiles (right) (*n*= 12).(c) Model predictions in the absence of microtubules (nocodazole condition), showing mitochondrial concentration (left), normalized membrane potential (center), and radial profiles (right). (d) Experimental measurements following microtubule disruption (10 µM nocodazole) showing mitochondria and DNA (left), normalized membrane potential (center), and corresponding radial profiles (right) (*n*= 28).

While our earlier experiments demonstrated that microtubules are not required to maintain the mitochondrial metabolic gradient, microtubules are central for *establishing* this gradient in our model: In the absence of microtubules, the model predicts that mitochondria would still be transported by cytoplasmic flows toward the chromosomal mass, but the spatial gradient in metabolic state would fail to emerge (Fig. 7 c, Supplementary Video 8▸). To test this prediction experimentally, we perturbed microtubules using nocodazole (10 *µ*M) throughout meiotic maturation. We observed that mitochondria were still transported toward the collapsed chromosomes at the cortex; however, the spatial gradient of mitochondrial membrane potential failed to establish (Fig. 7 d, Supplementary Video 9▸). These results are consistent with previous studies showing that nocodazole disrupts spindle assembly without abolishing actin-dependent cytoplasmic streaming [34, 41]. These results indicate that microtubules are required to *establish* the spatial patterning of mitochondrial metabolism. Furthermore, the qualitative agreement between the model’s predictions and our experimental results suggests that metabolism-associated microtubule interactions may contribute to the spatial sorting of mitochondria by their metabolic state during meiotic maturation.

### Polar body II extrusion selectively eliminates mitochondria during meiosis II

Having established a potential biophysical mechanism that sorts metabolically distinct mitochondria to the spindle, we next asked what functional role this spatial organization plays during meiotic division. The spindle’s position defines the site of asymmetric division. Given that high–membrane potential mitochondria accumulate near the metaphase II spindle, we hypothesized that these mitochondria are preferentially partitioned into the second polar body during meiosis II. To test this hypothesis, we activated metaphase II–arrested oocytes with *SrCl* _2_ (exposure to 10 mM *SrCl* _2_ for 2 hours) to induce anaphase II and second polar body extrusion (Fig. 8 a). We observed that mitochondria segregated into the second polar body exhibited significantly higher membrane potentials than those retained within the oocyte cytoplasm (Fig. 8 b). Because the polar body undergoes apoptotic degeneration and does not contribute to the developing embryo [48], this asymmetric segregation preferentially removes this specific mitochondrial subpopulation from the pool inherited by the embryo. These results suggest that spindle-driven spatial patterning of mitochondrial metabolism may serve as a quality-control mechanism in the female mammalian germline by shaping the mitochondrial population inherited by the embryo.

**Figure 8:**
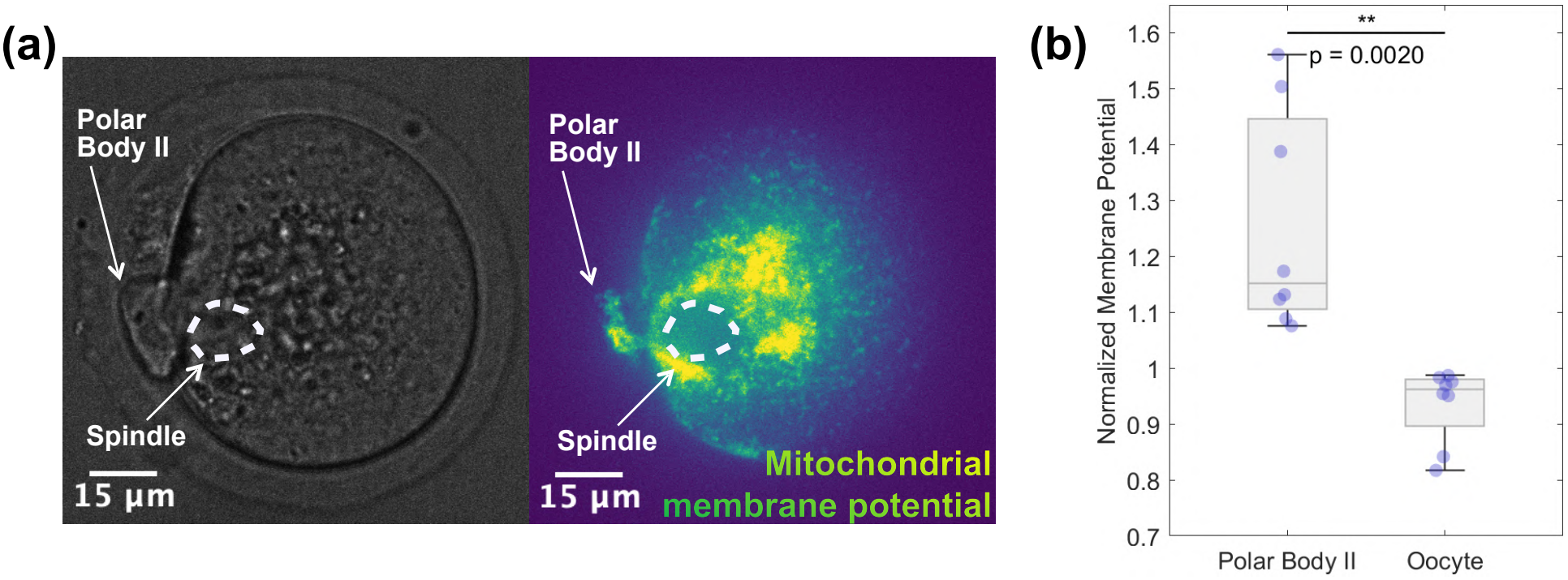
Spindle-driven patterning of mitochondrial metabolism biases mitochondrial segregation during polar body II extrusion. (a) Representative images of metaphase II–arrested oocytes following parthenogenetic activation with *SrCl* _2_ (10 mM), showing brightfield (left) and mitochondrial membrane potential (TMRM, right). (b) Quantification of mean normalized mitochondrial membrane potential in the polar body II and oocyte cytoplasm (median, interquartile range) (*n*= 8). Boxes show the median and interquartile range. Two-sided Welch *t*-test, *P*= 0.0020.

## Discussion

Our results suggest that the spatial variation in mitochondrial metabolism observed relative to the meiotic spindle is not induced by biochemical signals from the spindle or its associated structures directly modulating mitochondrial metabolism, but instead reflects intrinsic mitochondrial heterogeneity. Consistent with this, we observed that these spatially segregated subpopulations differ in the abundance of metabolic proteins, including ATP synthase, ANT1/2, mTFA and MIRO1. During meiotic maturation, mitochondria are spatially reorganized by two distinct cytoskeletal processes: (i) advection driven by actin-dependent cytoplasmic streaming, and (ii) preferential association of high–membrane potential mitochondria with microtubules. A minimal biophysical model incorporating these processes is sufficient to reproduce the emergence of subcellular metabolic patterning and its response to cytoskeletal perturbations. Finally, we observed that mitochondria partitioned into the second polar body exhibit a significantly higher membrane potential than those retained within the oocyte, suggesting that spindle-associated spatial patterning may serve a quality-control function by selectively eliminating mitochondria from the population transmitted to the embryo.

A central finding of our study is that mitochondrial metabolic heterogeneity is intrinsic to the organelle. Subcellular variation in mitochondrial structure and function—including differences in network morphology, cristae organization, and redox state—has been reported across many cell types [37, 39, 49, 50]. Such variation enables subcellular specialization, allowing distinct mitochondrial subpopulations to perform complementary functions in spatially localized regions [50, 51]. The mitochondrial pool is also tightly regulated; for instance, mitochondria with reduced membrane potential are selectively eliminated through quality-control pathways such as PINK1–Parkin-mediated mitophagy [23, 52], [53]. In *C. elegans* oocytes, mitochondrial GTP metabolism regulates oocyte mitochondrial dynamics and distribution during aging [54]. In mouse oocytes, we find that mitochondria exhibit spatial variation in metabolic state and protein composition. However, the origin of this heterogeneity—whether arising from differences in mitochondrial ultrastructure, mtDNA copy number, or localized protein turnover—remains unclear. Elucidating the molecular basis of these metabolic differences and how they are established during oogenesis will be an important direction for future work.

Our data demonstrate that spatial segregation of metabolically distinct mitochondria requires microtubules, and our model suggests that metabolism-associated microtubule interactions contribute to this process. While these results imply a coupling between mitochondrial metabolic state and microtubule-associated transport, the molecular basis of this interaction remains unresolved. Mitochondria–microtubule interactions are mediated by a network of outer membrane proteins, adaptor complexes, and motor proteins whose activities are sensitive to both cellular cues and intrinsic metabolic states [45, 55–57]. Adaptor proteins such as Miro and TRAK coordinate kinesin- and dynein-mediated transport, regulated by calcium signaling, metabolic cues, and post-translational modifications [55, 58–60]. Stress-induced phosphorylation of the TRAK regulatory helix provides one example of how cellular state can activate dynein and dissociate kinesin to regulate mitochondrial transport [61]. Additional mechanisms, including syntaphilin-mediated anchoring and ARMC1-dependent remodeling of transport complexes, further regulate mitochondrial positioning along microtubules [62, 63]. In mouse oocytes, depletion of Miro1 disrupts mitochondrial positioning and meiotic maturation [64]. Elucidating how mitochondrial metabolic state couples with these transport pathways during oocyte maturation remains an important direction for future work.

Our experiments and modeling suggest that cytoplasmic streaming facilitates long-range mitochondrial transport, while preferential microtubule association enriches high–membrane potential mitochondria at the metaphase II spindle. Importantly, our advection–binding model reveals a general biophysical principle that distinguishes mitochondrial transport from retention. Because cytoplasmic flows continuously redistribute material without generating local accumulation, advection alone cannot establish or maintain spatial segregation. Instead, spatial patterning is determined by the location and strength of binding interactions. This principle may extend broadly to other large cells in which cytoplasmic streaming is prominent. In systems ranging from Drosophila embryos and C. elegans to zebrafish zygotes and plant cells, cytoplasmic flows have been implicated in cargo delivery, cell size sensing, and polarity establishment [65–69]. Our results suggest that, in such systems, flows set the transport rate, while localized binding interactions determine spatial organization.

Why does the oocyte spatially sort metabolically distinct mitochondria relative to the meiotic spindle? Our observation that high–membrane potential mitochondria are preferentially partitioned into the second polar body suggests a potential quality-control mechanism prior to embryogenesis. Asymmetric segregation of aged or damaged mitochondria during cell division has been reported in stem cells and yeast [70–73]. In the germline, such regulation is particularly critical, as the oocyte’s mitochondrial population gives rise to all mitochondria in the developing organism [4, 5, 74]. By coupling cytoskeleton-mediated sorting to the inherent asymmetry of meiotic division, the oocyte may utilize the polar body as a disposal route to selectively exclude a subset of mitochondria from the pool inherited by the embryo. This mechanism provides a plausible biophysical contribution to mitochondrial purifying selection in the mammalian germline [5, 75–78], thereby shaping the mitochondrial population transmitted to support early development.

## Methods

### Oocyte collection, culture, and pharmacological treatments

#### Animals

All animal care and experimental procedures were conducted in accordance with the guidelines of the Institutional Animal Care and Use Committee (IACUC) at Harvard University (Protocol #11-16). Female B6C3F1/J mice aged 8–12 weeks were obtained from The Jackson Laboratory (stock #100010).

#### Oocyte collection and in vitro maturation (IVM)

To obtain germinal vesicle (GV)-stage oocytes, female mice were primed via intraperitoneal injection of 7.5 IU pregnant mare serum gonadotropin (PMSG; ProSpec). After 44–48 hours, mice were euthanized by carbon dioxide asphyxiation followed by cervical dislocation. Ovaries were surgically excised and transferred to a glass-bottom dish (Fluorodish; WPI Inc.) containing 500*µ*L of inhibitor medium covered with 3 mL mineral oil (LiteOil, CooperSurgical), pre-equilibrated to 37 ^*°*^C in 5% CO_2_. The inhibitor medium consisted of Advanced KSOM (EmbryoMax; Sigma-Aldrich) supplemented with 4 mg/mL bovine serum albumin (BSA; Sigma-Aldrich) and a meiotic inhibitor cocktail to maintain prophase I arrest: 10 µM 3-isobutyl-1-methylxanthine (IBMX; Sigma-Aldrich) and 50 *µ*M *N*^6^,2^*′*^-O-dibutyryladenosine 3^*′*^,5^*′*^-cyclic monophosphate (dbcAMP; Sigma-Aldrich) as previously described [79]. Ovaries were held with a 21-gauge needle and gently punctured using 30-gauge needles to release cumulus–oocyte complexes (COCs). Intact COCs were collected using a mouth-controlled pipette and transferred to a culture dish containing 200 µL inhibitor medium overlaid with 3 mL mineral oil, pre-equilibrated at 37 ^*°*^C in 5% CO_2_. COCs were allowed to recover for at least 1 hour. Cumulus cells were removed by gentle pipetting using a mouth-controlled pipette fitted with a 100*µ*m inner-diameter tip (StripperTip, CooperSurgical). To induce meiotic maturation, GV oocytes were washed through at least seven 200 µL drops of inhibitor-free culture medium (Advanced KSOM supplemented with 4 mg/mL BSA). For live-imaging experiments, oocytes were transferred to 2 *µ*L drops of culture medium under 2 mL mineral oil in glass-bottom dishes and maintained at 37 ^*°*^C in a humidified atmosphere containing 5% CO_2_ and 5% O_2_ using a stage-top incubator (ibidi GmbH).

#### Thawing of cryopreserved oocytes

Frozen metaphase II (MII) oocytes were obtained from Embryotech Laboratories (Haverhill, MA; strain B6C3F1) and stored in liquid nitrogen until use. Oocytes were thawed according to the manufacturer’s instructions. Briefly, straws were brought to room temperature for 2 min, after which oocytes were transferred sequentially through seven 100*µ*L drops of culture medium (Advanced KSOM supplemented with 4 mg/mL BSA) at room temperature. Oocytes were left in the final drop for 10 min before transfer to pre-incubated culture dishes containing 50*µ*L Advanced KSOM with 4 mg/mL BSA under 3 mL mineral oil. Thawed oocytes were allowed to recover in a humidified incubator (Panasonic) at 37 ^*°*^C and 5% CO_2_ for at least 1 hour prior to imaging or manipulation.

#### Parthenogenetic activation and polar body II extrusion

MII oocytes derived from in vitro maturation were parthenogenetically activated as previously described [80, 81]. Briefly, oocytes were incubated in Advanced KSOM supplemented with 10 mM strontium chloride (SrCl_2_) and 2 mM ethylene glycol-bis(*β*-aminoethyl ether)-N,N,N^*′*^,N^*′*^-tetraacetic acid (EGTA) for 2 hours at 37 ^*°*^C. Following activation, oocytes were washed three times in 200 µL fresh culture medium and monitored for second polar body extrusion.

### In vitro transcription and microinjection

#### mRNA synthesis

To simultaneously visualize microtubules and mitochondria in live oocytes, mRNAs encoding miRFP–MAP4–MTBD (microtubule-binding domain) and Mito–EGFP (mitochondrial targeting sequence) were synthesized *in vitro*. The plasmids pGEMHE–miRFP–MAP4–MTBD and pGEMHE–Mito–EGFP were a gift from Melina Schuh (Addgene plasmid #171487; [82],[83]). Capped and polyadenylated mRNAs were generated using the HiScribe T7 ARCA mRNA Kit (New England Biolabs) according to the manufacturer’s instructions. Following synthesis, mRNA was purified using the RNA Clean & Concentrator kit (Zymo Research), resuspended in molecular biology-grade water (Corning), and stored at −80 ^*°*^C until use.

#### Microinjection

Microinjections were performed as previously described [84]. Fresh GV-stage oocytes were placed in a glass-bottom dish containing inhibitor medium (Advanced KSOM supplemented with 4 mg/mL BSA, 10 µM IBMX, and 50*µ*M dbcAMP) under mineral oil at room temperature. Microinjection needles were pulled from borosilicate glass capillaries (Sutter Instrument) using a micropipette puller (Sutter Instrument). Injections were carried out on an inverted microscope (TE2000-E, Nikon) equipped with a 20× objective, crossed polarizers to enhance contrast, and a micromanipulation system (Narishige). mRNA mixtures were injected into the ooplasm at a final concentration of approximately 1 *µ*g/*µ*L at a volume corresponding to ~1% of the total oocyte volume using a pneumatic microinjector (PV850; World Precision Instruments). To facilitate membrane penetration, a brief negative capacitance overcompensation pulse was applied using an intracellular electrometer (IE-251A, Warner Instruments). Following injection, oocytes were allowed to recover for at least 1 hour in inhibitor-containing medium before the induction of meiotic maturation.

### Micromanipulation and intra-cytoplasmic spindle transfer (ICST)

#### Enucleation

Enucleation was performed using established micromanipulation protocols [35]. Thawed metaphase II oocytes (EmbryoTech) were incubated in Advanced KSOM supplemented with 5 *µ*g/mL cytochalasin D (Sigma-Aldrich) for 10 min. Oocytes were then transferred to a micromanipulation chamber consisting of 2 µL drops of culture medium overlaid with mineral oil on the inverted lid of a 30-mm Petri dish. Enucleations were performed in the continued presence of cytochalasin D on an inverted microscope (TE2000-E; Nikon) equipped with a 40× objective, crossed polarizers, and a micromanipulation system (Narishige). Oocytes were immobilized using a holding pipette (CooperSurgical) and oriented such that the metaphase II spindle was positioned at the equator, opposite the holding site. A small opening was created in the zona pellucida using a laser ablation system (ZILOS-tk; Hamilton Thorne). A biopsy micropipette (CooperSurgical) was introduced through the opening and positioned adjacent to the spindle. Controlled negative pressure was applied to aspirate the spindle along with a minimal volume of surrounding cytoplasm into the pipette. The pipette was then slowly withdrawn to detach the karyoplast from the oocyte. After enucleation, oocytes were washed three times in drug-free Advanced KSOM.

#### Intra-cytoplasmic spindle transfer (ICST)

To perturb spindle position without enucleation, we utilized an ICST protocol similar to previously described methods ([36]). Briefly, we depolymerized actin by incubating oocytes for 10 min in Advanced KSOM containing 5 *µ*g/mL cytochalasin D (Sigma-Aldrich). Cytochalasin D was maintained at the same concentration in the medium throughout the transfer. Oocytes were immobilized using a holding pipette and oriented with the metaphase II spindle positioned proximal to the holding pipette. A small opening was created in the zona pellucida using a laser ablation system (ZILOS-tk; Hamilton Thorne), and a biopsy micropipette was advanced through the ooplasm toward the meiotic spindle. The spindle was gently aspirated into the pipette tip along with a minimal volume of cytoplasm. Without withdrawing the pipette from the oocyte, the spindle was translocated across the cytoplasm to the opposite pole and carefully released by reversing the applied pressure. The meiotic spindle was retained within the cellular volume throughout the entire procedure.

### Live-cell imaging and mitochondrial membrane potential measurements

#### Live-cell staining

Oocytes were labeled either by expression of Mito–EGFP or by incubation with mitochondria-targeted dyes. For dye-based labeling, oocytes were incubated in culture medium containing either 100 nM MitoTracker Green FM (Thermo Fisher Scientific) for 2 hours or 100 nM MitoTracker Orange CMTMRos (Thermo Fisher Scientific) for 30 min at 37 ^*°*^C. Microtubules were visualized either by expression of miRFP–MAP4–MTBD or by incubation with 100 nM SiR–Tubulin (Spirochrome) or SPY555–Tubulin (1 × working solution; Spirochrome) for 30 min at 37 ^*°*^C. Chromosomes were labeled using SPY650–DNA (1 × working solution; Spirochrome) or Hoechst 33342 (1*µ*g/mL, Thermo Fisher Scientific). For all live-cell dye experiments, dyes were maintained in the culture medium throughout imaging. To measure mitochondrial membrane potential (Φ), oocytes were incubated in culture medium supplemented with 20 nM tetramethylrhodamine methyl ester (TMRM; Thermo Fisher Scientific) for 30 min at 37 ^*°*^C prior to imaging. TMRM was maintained in the imaging medium at the same concentration during acquisition.

#### Time-lapse microscopy

Long-term live imaging of *in vitro* meiotic maturation was performed using a custom-built spinning disk confocal microscope (Nikon Ti2000, Yokogawa CSU-X1) equipped with an EMCCD camera (Hamamatsu). Excitation was provided by solid-state lasers at 488 nm, 561 nm, and 640 nm with corresponding emission filters (514/30, red channel, 647 LP). Imaging was controlled using custom MicroManager software [85]. Oocytes were imaged using a 60× oil-immersion objective fitted with an objective heater (Bioptechs) and maintained at 37 ^*°*^C in a humidified atmosphere containing 5% CO_2_ and 5% O_2_ using a stage-top incubator (ibidi GmbH). Live imaging of pharmacological perturbations and post-ICSI dynamics was performed on a point-scanning confocal microscope (Leica TCS SP5) using a 63× water-immersion objective fitted with an objective heater (Bioptechs). Excitation was provided by solid-state lasers at 488 nm, 561 nm, and 640 nm, utilizing standard emission filters and HyD detectors equipped with Acousto-Optical Modulators. Imaging was controlled by Leica TCS SP5 software.

### Fluorescence lifetime imaging microscopy (FLIM)

#### Data acquisition

FLIM was performed on a custom-built multiphoton microscope based on a Nikon inverted microscope with a 40 ×, 1.25 NA water-immersion objective. The system incorporated a galvanometer scanner, a time-correlated single-photon counting module (SPC-150, Becker & Hickl), and a hybrid detector (HPM-100-40, Becker & Hickl). Two-photon excitation was provided by a tunable Ti:sapphire pulsed laser (Insight X3, Spectra-Physics) operating at 80 MHz with a pulse width of approximately 150 fs.

NADH and MitoTracker Orange were excited at 750 nm, with the laser power set to 3 mW at the objective for NADH imaging. A 505 nm dichroic mirror (Semrock) separated the emission signals. NADH fluorescence was collected through a 460/50 nm bandpass filter (Chroma), and MitoTracker Orange fluorescence was collected through a BrightLine 582/64 nm bandpass filter (Semrock). SiR-tubulin images were acquired sequentially using 800 nm excitation at 1.85 mW, with emission collected through a 676/37 nm bandpass filter (Semrock). MitoTracker Orange and SiR-tubulin remained in the imaging medium throughout acquisition at final concentrations of 10 nM and 100 nM, respectively. The detectors were protected from excitation light by 650 nm and 715 nm short-pass filters (Semrock).

Acquisition was controlled using custom LabVIEW software (National Instruments). Images were acquired at 1024 × 1024 pixels with a pixel width of 107.4 nm and an acquisition time of 60 s per frame.

#### FLIM data analysis

To quantify spatial gradients in metabolic activity, we grouped pixels from concentric rings, 80 pixels (8.592 *µ*m) wide, centered on the metaphase II spindle, and combined photon arrival times within each ring to generate population histograms. We fitted bins with at least 10^5^ photons in the fitting window. These histograms were modeled using a biexponential decay function:

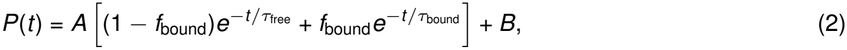

where *f* _bound_ is the fitted long-component amplitude fraction, used as the enzyme-bound NADH fraction in the model,*τ* _free_ and*τ* _bound_ are the fluorescence lifetimes of free and enzyme-bound NADH, respectively, *A* is the amplitude, and *B* accounts for background noise. To account for the instrument response function (IRF), the decay model was convolved with an experimentally measured IRF obtained from a urea crystal, which produces a second-harmonic signal with negligible lifetime. Model parameters were estimated using a Levenberg–Marquardt nonlinear least-squares fitting algorithm implemented in MATLAB [86].

To infer oxidative flux through the electron transport chain (*J*_ox_) from the FLIM parameters, we applied a previously calibrated coarse-grained NADH redox model [33]. In this model, ETC flux is given by

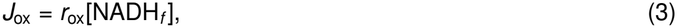

where [NADH_*f*_] is the concentration of free NADH and *r* _ox_ is the turnover rate of free NADH. The turnover rate is calculated as

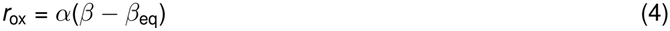

where the bound-to-free NADH ratio,*β*, is calculated directly from the fitted bound fraction as

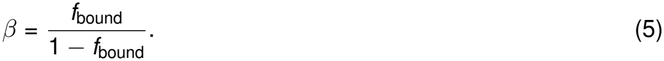

We use *α*= 5.40 s ^*−*1^ and equilibrium bound-to-free ratio*β* _eq_ = 0.3478 from the mouse-oocyte calibration of Yang et al. [33]. We estimated [NADH_*f*_] using Eq. 2a of Yang et al.:

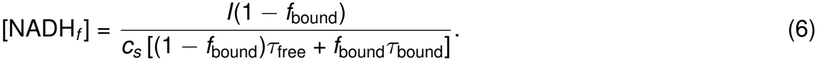

Here,*I* is the illumination-corrected NADH photon count in mitochondrial pixels per unit area and per unit effective acquisition time, pooled across frames, and *c*_*s*_ is the intensity-to-concentration calibration constant.

To obtain *c*_*s*_, we used the NADH solution calibration of Yang et al. with a pixel-area correction. We multiplied their intensity-versus-concentration slope, *S* _ref_ = 1310.7 photons s^*−*1^ *µ*m^*−*2^ *µ*M^*−*1^, by the ratio of the reference pixel area (*A*_ref_ = 0.185*µ*m ^2^) to our pixel area ( *A*_pix_ = (0.1074*µ*m) ^2^). Dividing the adjusted slope by the free-NADH solution lifetime (*τ*_sol_ = 0.30 ns) gave

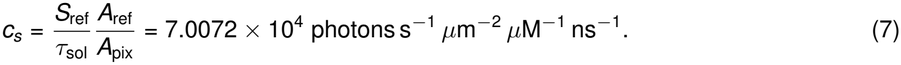

For the mean-lifetime heatmaps, we calculated mean photon arrival times per pixel and smoothed them with a Gaussian kernel (*σ* = 20 pixels).

### Immunofluorescence and fixed-cell imaging

#### Fixation and immunostaining

Immunofluorescence protocols were adapted from previously described methods [64, 87]. All incubation steps were performed in a humidified chamber, created by placing a damp tissue within a Terasaki 60-well plate (Greiner Bio-One). Oocytes were fixed in 4% paraformaldehyde (Electron Microscopy Sciences) in phosphate-buffered saline (Gibco) for 30 min at room temperature, followed by permeabilization in PBS containing 0.5% Triton X-100 (Sigma-Aldrich) for 30 min. Oocytes were blocked for 1 hour in PBS supplemented with 3% BSA.

#### Antibody incubation

Oocytes were incubated overnight at 4 ^*°*^C with the following primary antibodies: goat FITC anti-GFP (1:250, ab6662, Abcam), rabbit anti-ATP synthase subunit *α* (ATP5A, 1:25, ab176569, Abcam), rabbit anti-adenine nucleotide translocator 1/2 (ANT1/2, 1:20, ab220408, Abcam), anti-mitochondrial transcription factor A (mTFA, 1:25, ab307302, Abcam), anti-MIRO1 (1:100, NBP1-59021, Novus Biologicals), anti-succinate dehydrogenase subunit A (SDHA, 1:50, ab137040, Abcam), rabbit anti-citrate synthase (CS, 1:25, ab129095, Abcam), and rat anti-tubulin (YL1/2, 1:1000, ab6160, Abcam). Following primary antibody incubation, oocytes were washed three times for 10 min each in washing buffer (PBS containing 0.01% Triton X-100 and 0.1% Tween 20). Oocytes were then incubated for 2 hours at room temperature with secondary antibodies: donkey anti-rabbit Alexa Fluor 555 (1:200, ab150074, Abcam) and donkey anti-rat Alexa Fluor 647 (1:200, ab150155, Abcam) diluted in blocking buffer. Following secondary incubation, oocytes were washed three times for 10 min each in washing buffer.

#### Fixed-cell imaging

Stained oocytes were transferred to glass-bottom dishes (Fluorodish; WPI Inc.) containing 2*µ*L drops of Advanced KSOM supplemented with 1 *µ*g/mL Hoechst 33342 (Thermo Fisher Scientific) to label DNA. Drops were overlaid with 2 mL mineral oil to prevent evaporation. Imaging was performed on a spinning disk confocal microscope (Nikon Ti-E, Yokogawa CSU-X1) using a 60× oil-immersion objective. Images were acquired using *µ*Manager software.

### Image analysis and particle image velocimetry (PIV)

#### Image segmentation and spatial analysis

All image processing was performed using custom MATLAB scripts. We generated binary masks for mitochondria and the meiotic spindle from raw fluorescence images (MitoTracker Green/Mito–EGFP and SiR–Tubulin/miRFP–MAP4–MTBD, respectively) using a Gaussian smoothing filter (*σ* = 2 and 5 pixels, respectively) followed by intensity thresholding. To analyze spatial variation of mitochondrial metabolism or protein composition, we generated concentric ring-shaped masks around the meiotic spindle by iterative morphological dilation. The binary spindle mask was dilated by 22 pixels (~5 *µ*m), and the original mask was subtracted to define the first concentric ring (0–5*µ*m). This process was repeated iteratively on the expanded masks to generate a series of non-overlapping concentric rings of fixed width (5*µ*m) extending from the spindle surface to the cell periphery.

#### Ratiometric analysis of membrane potential and protein composition

Background signal was estimated from non-mitochondrial pixels and subtracted from the raw images for each channel independently. The mean fluorescence intensity of the potential-dependent probe (TMRM) and the mass-dependent probe (MitoTracker Green or Mito–EGFP) was calculated for mitochondria within each concentric ring. The radial intensity profiles for both channels were normalized independently. The normalized membrane potential, Φ, or protein abundance at a given distance *d* was then calculated as the ratio of the normalized intensities:

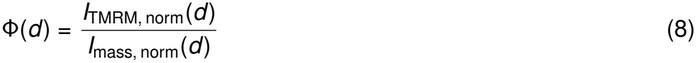

#### Particle image velocimetry (PIV)

Mitochondrial flow fields were quantified using PIV applied to time-lapse images of mitochondria labeled with Mito–EGFP. Z-stacks consisting of three optical sections were acquired every 15 min for 4 hours. Analysis was restricted to oocytes with spindles oriented approximately perpendicular to the imaging plane. Image sequences were preprocessed by generating maximum-intensity Z-projections, followed by applying a top-hat filter. Images were computationally rotated to align the spindle along the negative *x*-axis prior to analysis. PIV analysis was performed using the OpenPIV library in Python. Displacement fields between successive frames were computed using a standard cross-correlation algorithm. An interrogation window size of 32 pixels (≈ 7*µ*m) with 50% overlap (16 pixels, ≈ 3.5 *µ*m) was used for the final pass. Spurious vectors were removed using a signal-to-noise ratio threshold and replaced by local median filtering. Flow fields were computed for 3 independent oocytes. To generate averaged velocity maps, each cell was spatially aligned by centering on the oocyte centroid and rotating along the spindle axis. Mirror images of each dataset about the spindle axis were also included in the averaged analysis.

### Biophysical modeling and simulations

The advection–binding model was derived by taking the continuum limit of a Master Equation based on three biological rules: (i) unbound mitochondria undergo advection and diffusion; (ii) microtubule-bound mitochondria are stationary; and (iii) microtubule-binding strength is an intrinsic mitochondrial property that scales monotonically with metabolic state (Supplementary Information). We solved the resulting transport equations numerically using a finite-volume method implemented in Python. Simulations were performed on a two-dimensional polar grid consisting of 100 × 100 grid points. Microtubule density was represented by a static field centered one-quarter of the model oocyte radius from the cortex. The cytoplasmic velocity field was computed analytically by solving the incompressible Stokes equations in a two-dimensional disk with a tangential cortical slip profile adapted from Liao and Lauga [47] (Supplementary Information). We used a slip half-width of 60^*°*^ to match the experimentally observed vortex size. We set the mitochondrial diffusion coefficient to 0.36 *µ*m^2^ s^*−*1^, estimated using the Stokes–Einstein relation and previously measured cytoplasmic loss modulus values [88].

## Acknowledgments

The authors thank Xingbo Yang and Colm Kelleher for their critical review of the manuscript. This work was funded by awards from the National Institutes of Health (R01HD092550) and the National Science Foundation (PHY-2013874). We also acknowledge support from the CCBX program of the Center for Computational Biology of the Flatiron Institute.

## Supplementary Information

### Analytical solution for cortex-driven flow in a disk

To estimate the cytoplasmic flow field used in our model, we solved the steady Stokes equations for an incompressible fluid in a two-dimensional disk of radius *R*, representing the oocyte. The dimensionless equations are

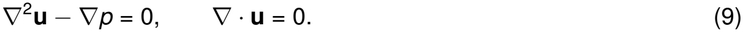

Velocity is measured in units of the peak cortical slip speed *U*_max_, and pressure in units of *µU*_max_*/R*, where *µ* is the dynamic viscosity.

#### Streamfunction formulation

To solve Eq. (9), we introduce a dimensionless scalar streamfunction *ψ*(*r, θ*) and define the radial and tangential velocity components by

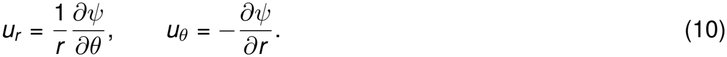

Here *r* is the radial coordinate divided by *R*, so the cortex is at *r* = 1, and *θ* increases counterclockwise from the positive *x*-axis. Substituting these components into the polar divergence gives

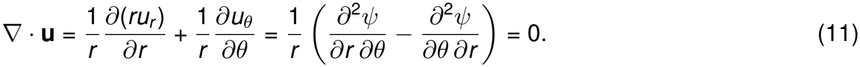

Thus the streamfunction automatically satisfies incompressibility.

The out-of-plane component of the curl of **u** is the vorticity *ω*. Substituting Eq. (10) gives

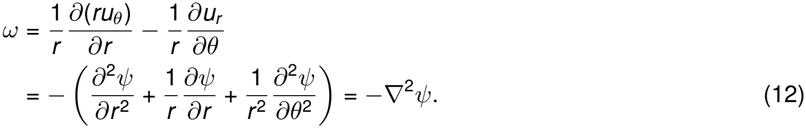

Taking the curl of the Stokes equation eliminates the pressure because ∇ × ∇*p* = 0. The resulting equation is ∇^2^*ω* = 0. Using *ω* = −∇^2^*ψ* then gives the biharmonic equation

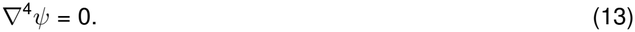

To solve for *ψ*, we use separation of variables, writing each mode as a radial function times either cos(*nθ*) or sin(*nθ*). For example, applying the polar Laplacian to *r* ^*k*^ cos(*nθ*) gives (*k* ^2^ − *n*^2^)*r* ^*k−*2^ cos(*nθ*). Applying it twice and setting the result to zero gives (*k* ^2^ − *n*^2^)[(*k* − 2)^2^ − *n*^2^] = 0. We require the streamfunction to be smooth in Cartesian coordinates at *r* = 0, so both velocity and vorticity are well defined there. The regular radial terms are *r* ^*n*^ and *r* ^*n*+2^ for each *n* ≥ 1 and 1 and *r* ^2^ for *n* = 0. The sine modes have the same radial dependence. The general regular streamfunction is therefore

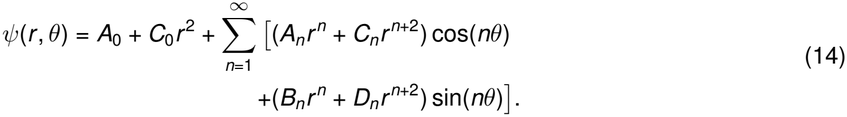

#### Cortical boundary conditions

To model the cytoplasmic flow driven by the cortical actin cap [34], we prescribed tangential slip at the cortex using the sine-squared profile of Liao and Lauga [47]. We centered the cortical cap at the spindle-facing angle *θ*_0_ = *π*. At the cortex, for 0 ≤ *θ <* 2*π*, we impose

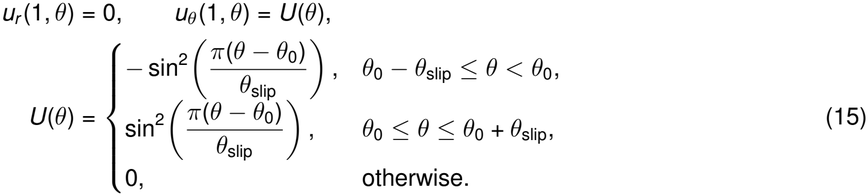

The radial condition prevents fluid from crossing the cortex. The sign of *U*(*θ*) makes the slip point away from the cap center on both sides. We used *θ*_slip_ = 60^*°*^ on each side of the cap center to match our experimentally observed vortex size.

Since *u*_*r*_ (1, *θ*) = *r*^*−*1^*∂*_*θ*_*ψ*(1, *θ*) = 0 at *r* = 1, *ψ* must be constant along the cortex. An additive constant has no effect on the velocity, so we set that constant to zero. The two boundary conditions on *ψ* are then

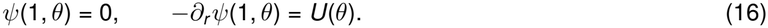

#### Applying the no-penetration condition

At *r* = 1, all radial powers in Eq. (14) equal one. Taking the angular derivative gives the radial velocity at the cortex:

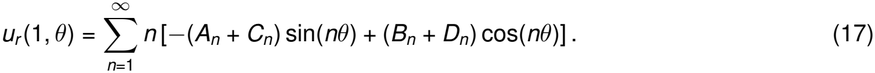

For this sum to vanish at every angle, each sine and cosine coefficient must vanish. Thus *C*_*n*_ = −*A*_*n*_ and *D*_*n*_ = −*B*_*n*_ for *n* ≥ 1.

#### Matching the tangential slip

The two slip arcs have equal magnitude and opposite sign, so *U*(*θ*) has zero angular mean. We expand it as

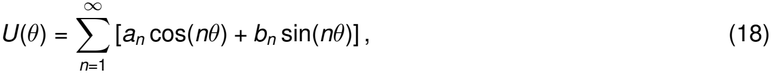

where *a*_*n*_ and *b*_*n*_ are the cosine and sine Fourier coefficients of the prescribed slip.

The cosine term *A*_*n*_(*r* ^*n*^ − *r* ^*n*+2^) cos(*nθ*) contributes the following cosine coefficient to the tangential velocity at the wall:

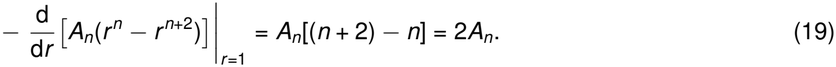

Matching the slip gives 2*A*_*n*_ = *a*_*n*_. The same radial derivative for the sine term gives 2*B*_*n*_ = *b*_*n*_. The angularly constant term contributes −2*C*_0_ to the wall slip. The zero mean slip sets *C*_0_ = 0, and the choice *ψ* = 0 at the cortex then sets *A*_0_ = 0. Thus

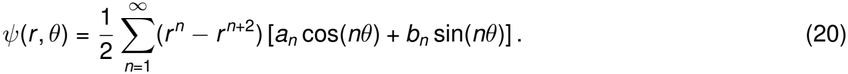

Differentiating gives the velocity components for *r >* 0:

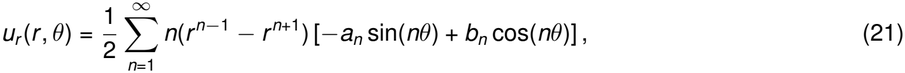

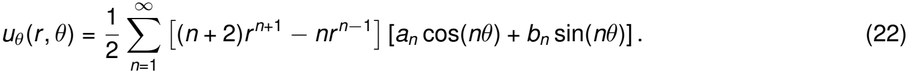

At *r* = 1, *u*_*r*_ vanishes and *u*_*θ*_ reduces to the Fourier series for *U*(*θ*).

#### Numerical evaluation and physical scales

We sampled *U*(*θ*) at 2048 equally spaced angles and used a discrete Fourier transform to calculate *a*_*n*_ and *b*_*n*_. For the plotted field, we retained the first 300 modes and obtained the velocity by finite differences of the streamfunction on the polar grid. In the finite-volume simulations, we evaluated the differentiated Fourier series directly at the grid faces using all available modes. To report the field in physical units, we used *R* = 30 *µ*m and the peak cortical slip speed *U*_max_ = 1.87 nm s^*−*1^ = 6.73 *µ*m h^*−*1^ from Liao and Lauga [47]. Dimensional velocities are *U*_max_**u**, and the characteristic time is *R/U*_max_ ≃ 4.46 h.

### Modeling mitochondrial transport and interactions with microtubules

#### Advection-Binding Model

We derive a continuum equation of motion for mitochondria starting from a microscopic lattice model. This approach follows standard derivations of drift–diffusion equations [89, 90]. Our model is motivated by three experimentally observed biophysical processes: (i) mitochondria undergo biased transport due to cellular flows, (ii) mitochondria associate with microtubules, and (iii) intrinsic mitochondrial metabolic state regulates mitochondria–microtubule binding affinity. We consider a minimal model in which mitochondria undergo stochastic motion in space and reversibly bind to microtubules. The microtubule density *ρ*(**x**) varies spatially but is assumed to be fixed in time. Mitochondria bound to microtubules are taken to be effectively immobile, whereas unbound mitochondria are free to move.

#### Microscopic lattice model

For simplicity, we first consider a one-dimensional system in which space is discretized into lattice sites separated by a distance *l*, and time advances in discrete steps of duration *τ*. Let *P*(*x, t*) denote the probability of finding a mitochondrion at position *x* at time *t*. At each time step, an unbound mitochondrion may hop to a neighboring lattice site or remain at its current position, whereas bound mitochondria do not move. Let *ν*_+_(*x*) and *ν*_*−*_(*x*) denote the probabilities to hop to the right and left, respectively, conditioned on the mitochondrion being unbound, and let *f* (*x*) denote the local probability that a mitochondrion is unbound. The stochastic dynamics are governed by the master equation

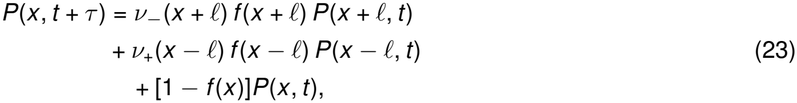

which explicitly conserves probability.

#### Continuum limit and Fokker–Planck equation

Assuming that *P*(*x, t*), *f* (*x*), and *ν*_*±*_(*x*) vary smoothly in space, we Taylor-expand Eq. (23) to second order in *l* and take the limit *l, τ* → 0 with *l/τ* and *l*^2^*/τ* fixed. Defining the drift velocity

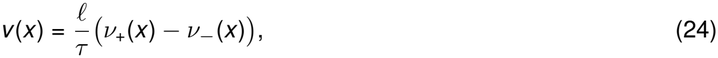

and the diffusion coefficient

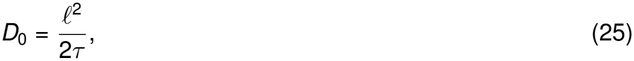

we obtain the Fokker–Planck equation

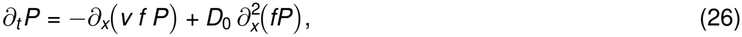

which describes the evolution of the single-mitochondrion probability density.

#### Generalization to higher dimensions and concentration dynamics

Generalizing Eq. (26) to *d* spatial dimensions yields

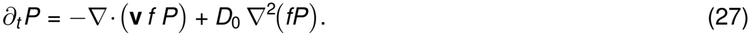

We now introduce the mitochondria concentration field

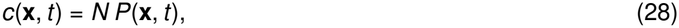

where *N* is the total number of mitochondria, assumed constant. Multiplying Eq. (27) by *N* yields the continuum equation of motion

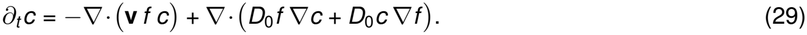

#### Local binding-unbinding equilibrium

To close the model, we determine the unbound fraction *f*. If unbound mitochondria bind microtubules with rate *k*_on_ and unbind with rate *k*_off_, and if binding and unbinding occur on timescales much faster than transport, then the bound and unbound populations are locally equilibrated. This implies

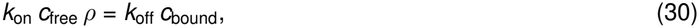

where *c*_free_ and *c*_bound_ denote unbound and bound mitochondria, respectively. The fraction of unbound mitochondria is therefore

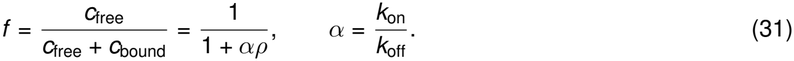

Substituting Eq. (31) into Eq. (29) yields the final equation of motion

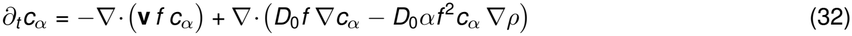

The advective term −∇ · (**v** *f c*) describes transport of mitochondria by cellular flows, which acts only on unbound mitochondria. The first diffusive term, *D*_0_*f* ∇*c*, represents a random, diffusive-like motion of free mitochondria, with an effective diffusion coefficient reduced by the local unbound fraction. The second diffusive contribution, −*D*_0_*αf* ^2^*c* ∇*ρ*, arises from spatial variation in microtubule density and reflects corresponding spatial variation in mitochondrial mobility due to binding. Because microtubule density determines the fraction of unbound mitochondria, gradients in *ρ* produce gradients in effective diffusivity. Random motion in a spatially heterogeneous binding landscape leads to accumulation in regions of higher microtubule density through locally reduced mobility.

#### Steady-state solution

Equation (32) can be written in flux form,

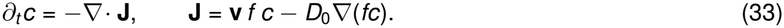

We consider a closed domain with zero-flux boundary conditions,

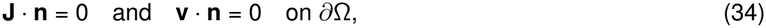

where **n** is the outward normal.

At steady state, ∇· **J** = 0. For incompressible flows ∇· **v** = 0, and the steady-state solution is

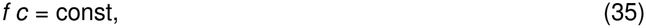

or equivalently

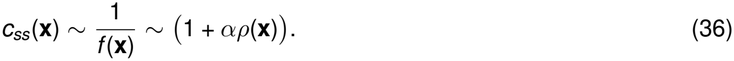

Thus, the steady-state distribution of mitochondria is determined solely by the spatial distribution of microtubules and the binding affinity *α*, independent of the detailed structure of the flow field.

#### Dynamics of relaxation to steady state

Relaxation to steady state is governed by the combined effects of advection and diffusion. For a system of characteristic size *L*, the diffusive relaxation timescale is

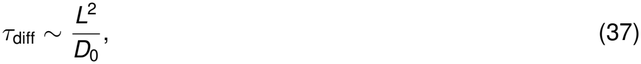

whereas the advective timescale is

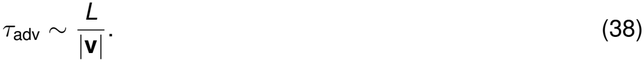

In the absence of strong advection, relaxation occurs diffusively on a timescale *O*(*L*^2^*/D*_0_). Advection does not alter the steady state but can accelerate relaxation by enhancing spatial mixing.

## Supplementary Figures

**Figure S1:**
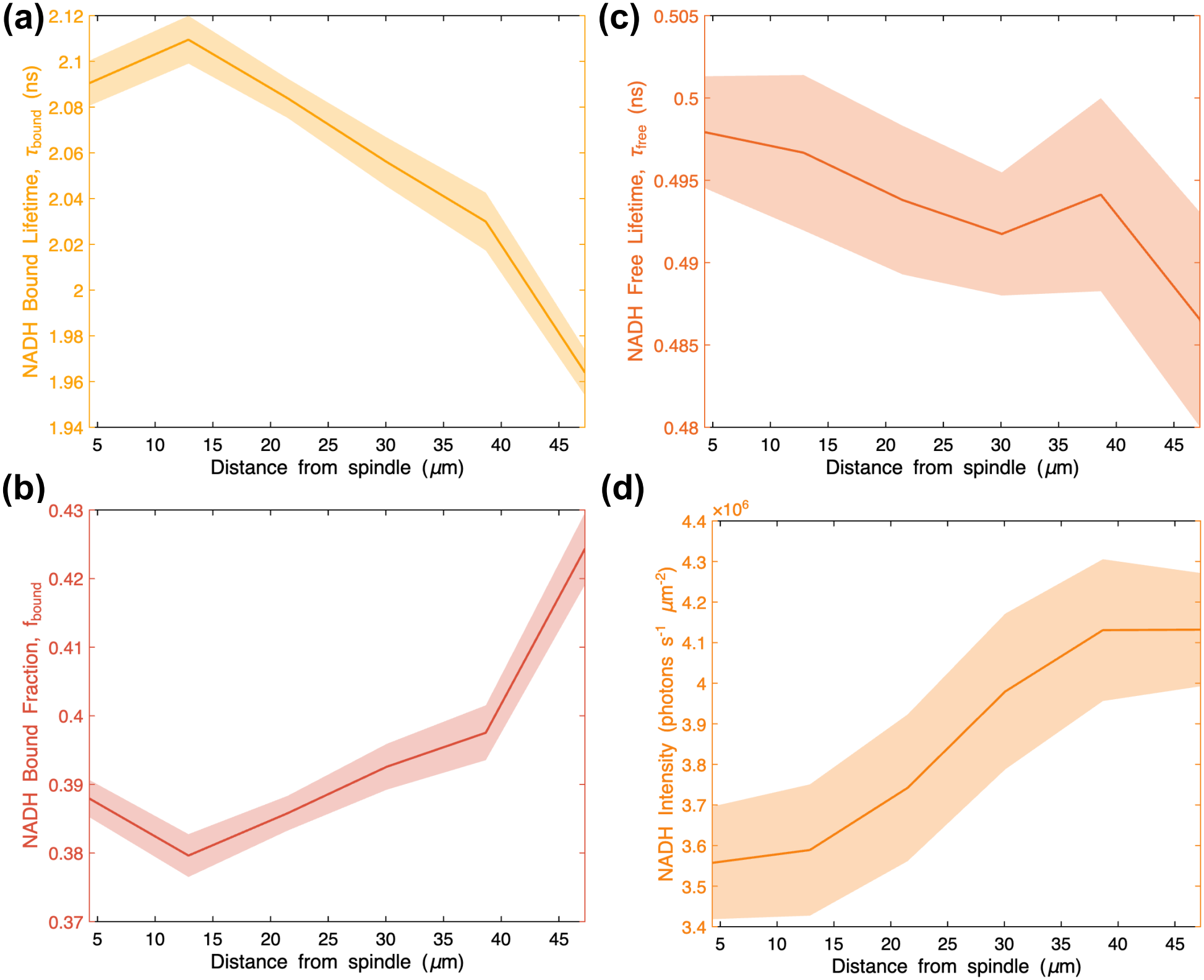
Spatial profiles of mitochondrial NADH FLIM parameters around Metaphase II Spindle. (a) NADH Bound lifetime (*τ*_bound_), (b) NADH Bound fraction (*f*_bound_), (c) NADH free lifetime (*τ*_free_), and (d) Illumination-corrected NADH fluorescence intensity per unit area and effective acquisition time. Profiles are plotted as a function of distance from the metaphase II spindle boundary, using the same distance bins as Fig. 1d. Solid lines show the mean across oocytes, and shaded bands indicate the s.e.m. (*n* = 22)

**Figure S2:**
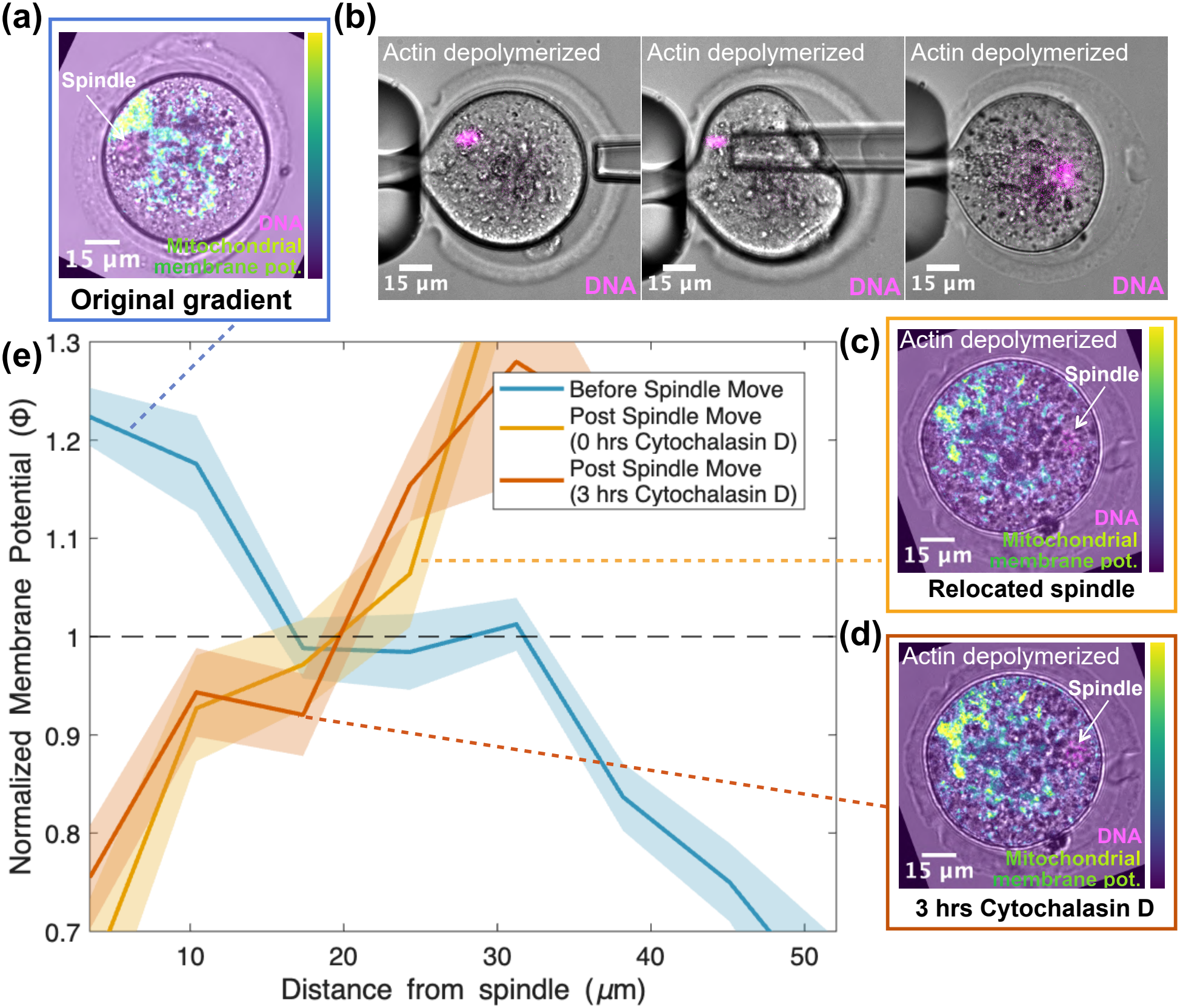
Metabolic patterning is uncoupled from spindle position in the absence of actin-dependent transport. (a) Representative metaphase II–arrested oocyte showing the original spatial gradient of mitochondrial membrane potential, with high–membrane potential mitochondria enriched near the spindle. (b) Micromanipulation strategy for spindle repositioning. Under actin-depolymerized conditions (cytochalasin D, 5 *µ*g/mL), the spindle is displaced to the opposite pole using a biopsy pipette and micromanipulator. (c) Representative oocyte following spindle relocation in the presence of cytochalasin D (d) Representative oocyte maintained in cytochalasin D for 3 hours after spindle relocation (e) Quantification of normalized mitochondrial membrane potential as a function of distance from the spindle under control conditions (blue), after spindle relocation in cytochalasin D (orange), and after 3 hours in cytochalasin D following spindle relocation (red) (mean ± s.e.m.) (n=10).

**Figure S3:**
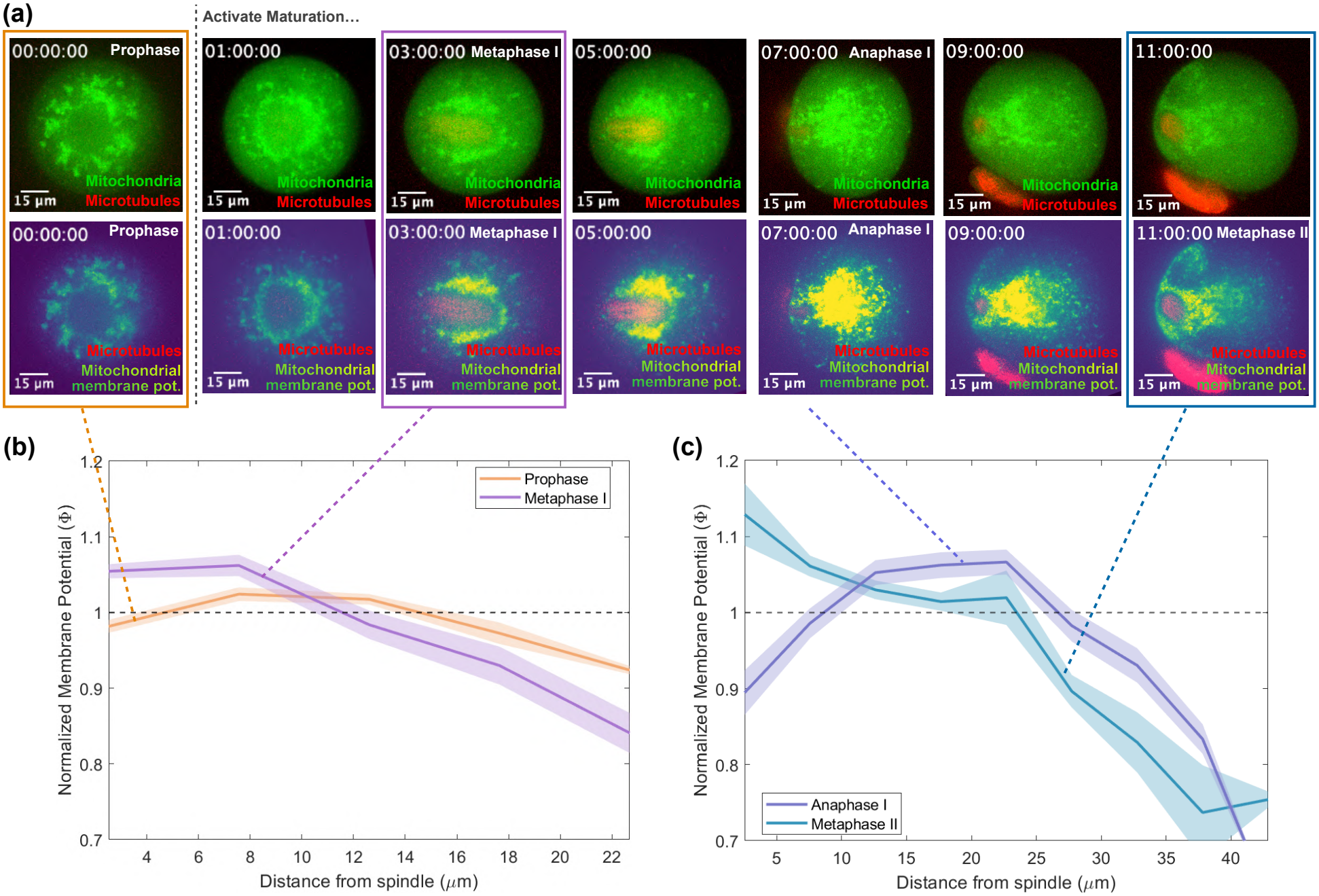
Temporal evolution of mitochondrial metabolic patterning during meiotic maturation. (a) Representative time-lapse images of mitochondrial distribution (mEGFP, green) and microtubules (SiR-tubulin, red), with corresponding mitochondrial membrane potential (TMRM), across meiotic maturation from prophase I through metaphase II. (b) Quantification of normalized mitochondrial membrane potential as a function of distance from the spindle during early stages of maturation (prophase I and metaphase I) (mean ± s.e.m) (n=12) (c) Quantification of normalized mitochondrial membrane potential as a function of distance from the spindle during later stages (anaphase I and metaphase II) (mean ± s.e.m) (n=12).

## Notes

### Competing Interest Statement

The authors have declared no competing interest.

